# Multi-omic characterisation of *Tritrichomonas foetus* cell surface antigens

**DOI:** 10.64898/2026.12.08.772286

**Authors:** Andrew P. Jackson, Katy A. Martin, Sourav Banerjee, Eleanor Senior, Adam Hart, Manuel Banzhaf, Nick Bailey, Scott A. Chisholm, Craig W. Duffy, Luca Lenzi, Catherine Hartley, Robert P. Hirt, Ross F. Waller, Matthew T. Brewer

## Abstract

*Tritrichomonas foetus* is a trichomonad parasite of vertebrates and the cause of bovine trichomonosis across the United States and elsewhere. Current and future control of this disease, which remains a substantial cost to livestock production, depends on reliable parasite antigens for diagnosis and vaccination. Here, we integrate multiple omic approaches including subcellular spatial proteomics, in vivo and single-cell transcriptomics, populations genomics and immunogenicity assays to infer *T. foetus* cell surface proteins and to examine their potential antigenicity. We identify a suite of *T. foetus*-specific proteins that are i) likely to be expressed at the cell surface, ii) strongly expressed in vivo and by most cells in vitro, iii) structurally uniform across diverse parasite strains, and iv) reliably immunogenic in natural infections. This work provides a quantitative and holistic analysis of the *T. foetus* cell surface protein architecture in vivo and at the single cell level. Antigens we characterise in detail, such as secreted cysteine peptidase and a galactose-binding transmembrane protein, are diagnostic disease markers that could be used to immunise or for monitoring and preventing bovine trichomonosis in livestock herds.

## Introduction

Trichomonads are unicellular parasites of humans and animals (Maritz et al. 2014). They include the human pathogen *Trichomonas vaginalis* and its close relatives in other mammals and birds (Amin et al. 2014; Petrželková et al. 2019; Alrefaei et al. 2019), as well as the gastrointestinal pathogen *Dientamoeba fragilis* (Stark et al. 2016) and *Tritrichomonas foetus*, the subject of this study and a widespread pathogen of cattle (Ondrak 2016, Hermadi et al. 2024), other livestock and cats (Bastos et al. 2019).

The best understood trichomonad disease is human trichomoniasis, an infection of the vaginal epithelium by *T. vaginalis*, that is the most common non-viral sexually transmitted infection in humans with a global prevalence of around 250 million (Mercer & Johnson 2018, Alsaad, 2022). The parasite cell surface is crucial to adherence and pathogenesis (Land & Wrischnik 2013; Mercer & Johnson 2018). *T. vaginalis* adheres to host cells through molecular interactions between parasite surface moieties, especially lipophosphoglcyans (LPG; Lehker & Sweeney 1999; da Silva et al. 1999) and host proteins such as galectin-1 [Okumura et al. 2008], laminin and fibronectin [Miranda-Ozuna et al. 2019]. Membrane-bound adhesins, encoded by the parasite-specific bspA-like and pmp-like gene families, are prominent features of the *T. vaginalis* genome [Carlton et al. 2007; Sullivan et al. 2025]. These genes, which evolved by a combination of horizontal gene transfer from bacteria and gene duplications (Carlton et al. 2007) and are found as large gene families in all trichomonad genomes examined thus far and have diverse roles in pathogenesis and virulence besides adhesion to host cells (Noël et al. 2010; Hirt et al. 2011; Handrich et al. 2019, Mpeyako et al. 2024).

Although not particularly closely related to *T. vaginalis* (Boscaro et al. 2024), *T. foetus* is also a sexually transmitted trichomonad parasite and causes bovine trichomonosis, a venereal disease in cows. It causes infertility, abortion, and embryonic and early foetal death (Hermadi et al. 2024) due to parasite cytotoxicity combined with antiparasitic inflammatory reactions (Petrópolis *et al*., 2008). Bovine trichomonosis has a world-wide distribution and, where cattle are naturally reproducing, may be a frequent challenge. Transmission in cattle is primarily by coitus, but mechanical transmission by veterinary insemination instruments or gynaecological examination can occur (Bondurant 2005). Bulls over 3–4 years old are the main disease reservoir as they can be long-term carriers, whereas most cows clear the infection spontaneously (Ondrak 2016). Across the Americas and Africa, disease prevalence is generally low (<10%; Dabrowska et al. 2019) but wherever natural insemination is practiced the disease persists; a recent survey of 25 US states confirmed that it remains a significant risk to large herds (Martin et al. 2021). In addition, *T. foetus* has been reported in pigs (Dabrowska et al. 2019) and from cats, where the parasite causes a gastrointestinal disease (Yao & Köster 2015), although it is unclear if the parasites routinely crossed species boundaries. While the widespread use of artificial insemination has reduced *T. foetus* prevalence in cattle, infection prevalence in cats (Bell et al. 2010; Kingsbury et al. 2010) and pigs (Doi et al. 2013; Li et al. 2015) may be up to 80%, dependent on conditions.

Reductions in the breeding efficiency in dairy and beef cattle mean that bovine trichomonosis causes significant financial loss (Rodning *et al*., 2008), estimated to reach around 1 billion US dollars per year in the US alone (Martin et al. 2021). Diagnosing and preventing *T. foetus* infection is therefore a priority. Diagnosis is generally achieved by cell culture or DNA assay (Oyhenart 2018; Ginter Summarell et al. 2018) and antigen-based tests are not well developed. A partially efficacious, killed whole-cell vaccine is commercially available and has therapeutic benefits but it does not prevent infection (Baltzell et al. 2013) and improved formulations are a research priority (Ortega-Mora et al. 2022; Santos et al. 2025). However, the venereal transmission of bovine trichomonosis, and its lack of environmental reservoirs, mean that diagnosis and removal from breeding stock is likely the best way to control disease (Yao 2013).

As with *T. vaginalis*, *T. foetus* cell surface antigens are known to participate in adhesion, for example through LPG (Gould et al. 2017a), as well as in parasite development (Pereira-Neves et al. 2014) and nutrient acquisition (De Jesus et al. 2011). Improved diagnostic and therapeutic tools to reduce the burden of bovine trichomonosis depend on an accurate knowledge of *T. foetus* surface antigens. Both transcriptomic and proteomic analysis has been made of parasite antigens (Huang et al. 2013; Abdala et al. 2023; Rivero et al. 2024) and of strain differences thereof (Morin-Adeline et al. 2014, 2015; Stroud et al. 2017; Alonso et al. 2022). Surface proteomes have identified abundant antigens that resemble features of *T. vaginalis* (Abdala et al. 2023; Rivero et al. 2024)), however, the small number of experimentally recognised proteins provided no holistic understanding of the *T. foetus* antigenic repertoire.

Our aim is to characterise the *T. foetus* cell surface-expressed proteome by integrating multiple omic approaches, both to identify *T. foetus* antigens that could be developed into novel disease biomarkers but also better understand the conserved features of all trichomonad cell surfaces. We begin by finding all genes with in-silico predicted surface expression in the *T. foetus* genome. We then resolve the most abundant and immunogenic proteins from among these possibilities by means of subcellular spatial proteomics, in vivo transcriptomics, in vitro single-cell transcriptomics and targeted immunogenicity assays.

## Results and Discussion

### A cell surface proteome predicted from the *T. foetus* (Belfast) genome sequence

We produced a genome sequence for *T. foetus* (Belfast) using the PacBio platform; its dimensions are compared with other *T. foetus* sequences in Table S1. The genome assembly consists of 137,392,143 bp distributed among 2,165 contigs (N50 = 106,529 bp), the longest of which is 591,075 bp. The total genome length is comparable to two recent, chromosome-level genome assemblies by Abdel Glil et al. (2024) and Santos et al. (2026). We annotated 26,595 protein-coding gene models in *T. foetus* (Belfast) with EGGNOG, which are catalogued in Table S2. A brief comparison with *T. vaginalis* predicted proteins is shown in Figure S1 (Data file 1). Like *T. vaginalis*, most *T. foetus* genes (68.9%) present no immediate evidence for functional annotation, reflecting the divergence of the parabasalid lineage within eukaryotes (Figure S1A). The proportions of conserved genes in functional categories are generally similar in *T. foetus* and *T. vaginalis* (Figure S1B). Clustering of *T. foetus* and *T. vaginalis* predicted proteins (Figure S1D, Data file 2), shows that 63.5% and 81.7% sequences are species-specific respectively (either in-paralogs or unclustered), which reflects the presence of large multi-copy gene families in *T. foetus* and *T. vaginalis*. The bspA surface protein family provides a rare example of a large gene family that is conserved (Figure 1).

**Figure 1.**
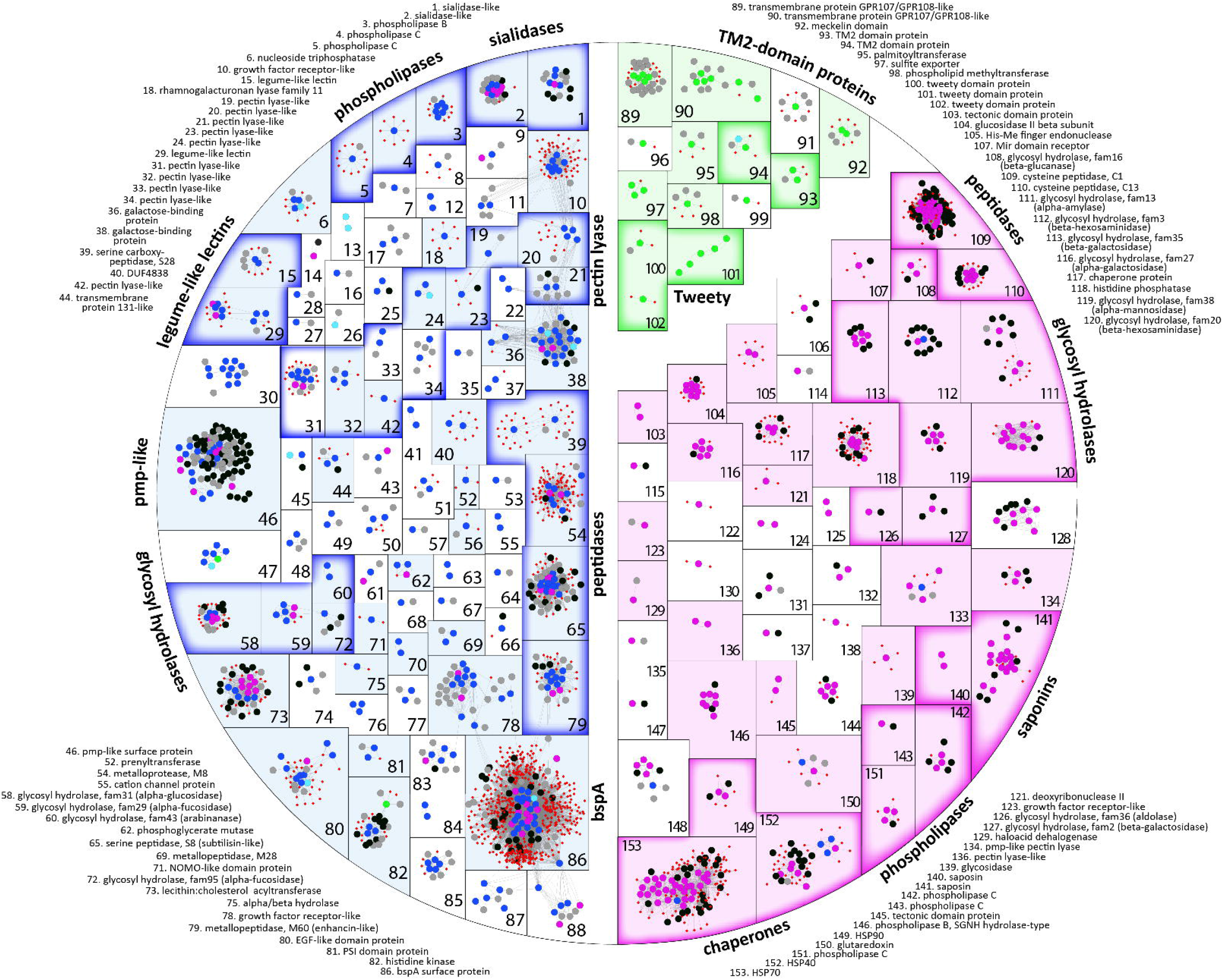
Classification of *Tritrichomonas foetus* (strain Belfast) gene families in the in-silico cell surface proteome (isCSP). 1248 protein coding genes with predicted signal peptides were used to search all *T. foetus* and *Trichomonas vaginalis* genes for homologs using HMMER. The resultant gene families are arranged by predicted protein topology: predominantly single-span transmembrane proteins (blue, left), multi-span transmembrane proteins (green, top), and secreted proteins (purple, right). Throughout, genes are represented by coloured dots and are connected to homologous genes (as determined by HMMER score) by lines. Circles are shaded according to the predicted protein topology: blue (surface, single-span transmembrane protein, facing outwards), light blue (surface, single-span transmembrane protein, facing inwards), purple (secreted), green (surface, multi-span transmembrane protein), grey (intracellular transmembrane protein), black (intracellular non-membrane protein). Homologous *Trichomonas vaginalis* genes are indicated by red diamond shapes. Individual gene families are bounded and numbered; the identities of the families are listed in Supplementary Material. Families with structural annotation have a shaded background, with details provided in the surrounding key. Where multiple families have the same structural annotation, these are grouped together, labelled and bounded with bold shading.

To produce a complete picture of likely *T. foetus* cell surface antigens from the gene annotation, we abstracted an in-silico cell surface proteome (‘isCSP’) comprising all *T. foetus* protein sequences with predicted signal peptides. This identified 1445 protein-coding sequences, of which 196 sequences were single-copy, that is, they had no homologs within the *T. foetus* genome. Naturally, this is not completely accurate because it is subject to both false negatives (i.e. proteins targeted with non-canonical trafficking signals; for example, secretion via phagolysosomes (Zimmann et al. 2022) or exosomes (Twu et al. 2013; Nievas et al. 2018; Kochanowsky et al. 2024)) and false positives (i.e. expression in intracellular membranes). To accommodate these possibilities, we identified all homologs of signal peptide-containing sequences in *T. foetus* and included these in downstream analyses. This captures surface-located proteins that lack signal peptides, in error or in fact, and identifies gene families with potential roles across multiple locations. We also included *T. vaginalis* homologs to assess evolutionary conservation of cell surface gene families. The resultant cohort was curated to remove obvious intracellular proteins or those where the signal peptide was called in error (i.e. false start codon).

The isCSP includes 1248 protein-coding sequences that organise into 153 gene families (Figure 1, Table S3). Figure 1 depicts all families in the cell surface proteome as gene networks, subdivided into predominantly single-span transmembrane proteins (Fams 1-88), multi-span transmembrane proteins (Fams 89-102), and secreted proteins (Fams 103-153). Multi-span transmembrane proteins (green spots in Figure 1) such as transporters (e.g. Fam97), Tweety domain-containing proteins that may form chloride channels (Fam100-102) and possible G protein-coupled receptors (e.g. Fam89, 90) and TM2 domain-containing proteins (Fam93, 94) that may function in signal transduction, reassure us that the isCSP is capturing typical plasma membrane components.

Single-pass transmembrane proteins containing annotated domains (blue spots in Figure 1) are typically predicted to adopt a topology in which the domain-containing portion is exposed extracellularly, with ≥75% of the protein sequence predicted to lie outside the cell in 277 of 295 cases. These proteins typically belong to families containing domains with established cell-surface functions; for instance, Fam15 and 29 contain legume-lectin domains that potentially bind carbohydrates, while Fam22, 36 and 38 contain galactose binding-like domains. These families may function in sensing or adhering to the host mucosal environment or microbiota. Various growth-factor receptor families (Fam10, 78, 80) may be cell surface receptors that regulate parasite gene expression by activating intracellular signalling cascades.

The *T. foetus* cell surface also features abundant hydrolytic enzymes, such as serine and metalloproteases (Fam39, 54, 65, 69, 79) sialidases (Fam1-2) and phospholipases (Fam3-5), which are likely required for degradation and infiltration of host mucosa. Cell-surface and secreted hydrolytic enzymes produced by mucosal parasites such a *T. foetus* may act on the mucus layer and its mucins and associated glycans, as well as epithelial cell-surface proteins and glycoconjugates from the glycocalyx, extracellular-matrix and intercellular-junction components, soluble and membrane-associated immune factors, and molecules or structural components derived from the resident microbiota (Riestra et al. 2022; Hart et al. 2025). In doing so, they enable nutrient acquisition, tissue invasion, immune modulation and manipulation of the local microbial community, which, in combination, promote mucosal colonisation across several species and contribute to damaging inflammation.

Among the predicted secreted proteins there are again diverse hydrolytic enzymes, such as cathepsin cysteine peptidases (Fam109, 110), phospholipases (Fam142, 143, 151) and glycosyl hydrolases (Fam108, 111, 112, 113, 116, 126, 127). As with similar membrane-bound proteins, these families are likely secreted to degrade sugars and other host macromolecules for feeding, for parasite attachment or targeting the microbiota (Riestra et al. 2022; Hart et al. 2025). In addition to these, there are three families of chaperone proteins (HSP40, HSP70 and HSP90); in addition to their roles in stabilising protein folding in the Golgi and ER, these chaperones may be secreted to perform similar functions at the mucosal interface.

Previous proteomic analyses have examined *T. foetus* membrane-bound (Rivero et al. 2024) and secreted proteins (Abdala et al. 2023). Note that, in both proteomes, there were relatively few proteins present in all proteomic replicates (66 and 121 respectively) and neither could avoid contamination by non-surface proteins from their analyses. Of the proteins reported by Rivero et al. (2024), 45.4% (30) are in the isCSP, including six sialidase-like proteins (Fam2) and five phospholipase B (Fam3) as well as uncharacterized proteins (Fam30, 53, 85) and a single bspA protein (Fam86), which corresponds to the third-most abundant bspA transcript in this study (KHU34_007128). The remaining proteins observed by Rivero et al. (2024) but absent from the isCSP were often associated with intracellular membranes or vesicles (calnexin, calreticulin, synaptobrevin) or lack a canonical signal peptide (e.g. Tetraspanin). Only 10.7% of the secretome reported by Abdala et al. (2023) is found among isCSP proteins; this fraction does include phospholipase B, a sialidase-like protein, and uncharacterized proteins (Fam30, Fam42), but consists mostly of typically intracellular proteins (e.g., ras GTPase proteins).

When comparing the *T. foetus* isCSP to *T. vaginalis*, 84 protein families (55%) are conserved in both species. Besides various proteases and glycoside hydrolases, these also included the enigmatic bspA family, the largest *T. vaginalis* gene family and similarly the second largest gene family in *T. foetus* (80 copies). Other notably conserved families include Fam10, a family of growth factor-like proteins, Fam118, a family of histidine phosphatases, which may function inside and outside the cell, and several pectin lyase-like families (Fam20, 31, 32, 34 and 42). These families reflect the ‘typical’ trichomonad surface architecture, which we may expect to find in other species in the future. Yet there are 69 families that have no homologs in *T. vaginalis* and are potentially *T. foetus*-specific.

These include Fam38, a family of type-1 transmembrane proteins that contain a galactose-binding domain (29 copies) and other pectin lyase-like families (Fam19, 21, 23, 24, 33, 136), but most notably Fam46, characterised by the polymorphic outer membrane protein repeat of *T. vaginalis* pmp proteins. Although not close in enough in sequence to cluster together, the presence of this pmp protein domain in both species suggests that pmp-like proteins may be conserved surface antigens across trichomonads (Handrich et al. 2019).

We have considered all possible in-silico cell surface-expressed genes in the *T. foetus* genome, based on the presence of a canonical signal peptide in the predicted protein (or homology with such a protein). The isCSP contains an array of receptors, transporters, hydrolytic enzymes and chaperones, the protein domains of which are recognisable and familiar features of eukaryotic cell surfaces. Yet there are 60 further families (39%) that are hypothetical and have no known structural affinity, with respect to either their amino acid sequences or predicted tertiary structures. These are unshaded in Figure 1 and include Fam30 and Fam83, two families of *T. foetus*-specific type-1 transmembrane proteins with multiple copies, and Fam128, a family of secreted proteins conserved in *T. foetus* and *T. vaginalis*. Before examining the antigenic properties of isCSP proteins, we validated their predicted cell surface location using subcellular spatial proteomics.

### Subcellular spatial proteomics corroborates the surface location of many *T. foetus* proteins

To generate a spatial proteome, we used the Data-Independent Acquisition Location of Organelle Proteins (DIA-LOP) method which gently disrupts cells before dispersing organelles and cellular particles according to their buoyant densities or sedimentation properties on gradients of density or centrifugal force. The correlations of individual protein abundance distribution on these gradients provide evidence of their shared association within a subcellular niche. For *T. foetus* trophozoites we combined two complementary fractionation experiments to maximise subcellular niche resolution: differential centrifugation-based DIA-LOP-dc and density gradient-based DIA-dLOP [Geladaki et al. 2019; Villaneuva et al. 2024; McCaskie et al. 2025]. Each protein’s abundance distribution profile across the ten and nine density gradient/centrifugation speed fractions, respectively, was determined by label-free quantitative mass spectrometry. Across the two gradients, 6945 abundance distribution profiles were recorded in total, with 3470 proteins common to both experiments.

To visualise proteins with shared profiles across the 3470 common proteins, as evidenced their colocation in the cell, the concatenated profile data were projected into two dimensions by t-distributed stochastic neighbour embedding (t-SNE; Figure 2A). Organelle marker proteins, assigned by homology with characterised or common protein functions, where projected in these data and resolved into discrete clusters. These include clusters representing the flagellar apparatus, plasma membrane/endomembrane system, Golgi and trans-Golgi network, endosome and lysosome (Figure 2A). This confirms that the combined DIA-LOP-dc/DIA-dLOP dataset captures biologically meaningful subcellular resolution across the major organelles of the trophozoite. The plasma membrane/endomembrane occupied a single contiguous region of the embedding, consistent with endocytic/exocytic cycling of this dynamic cell interface. When predicted signal peptides were projected on this map a clear enrichment was also seen in this same region (Figure 2B).

**Figure 2.**
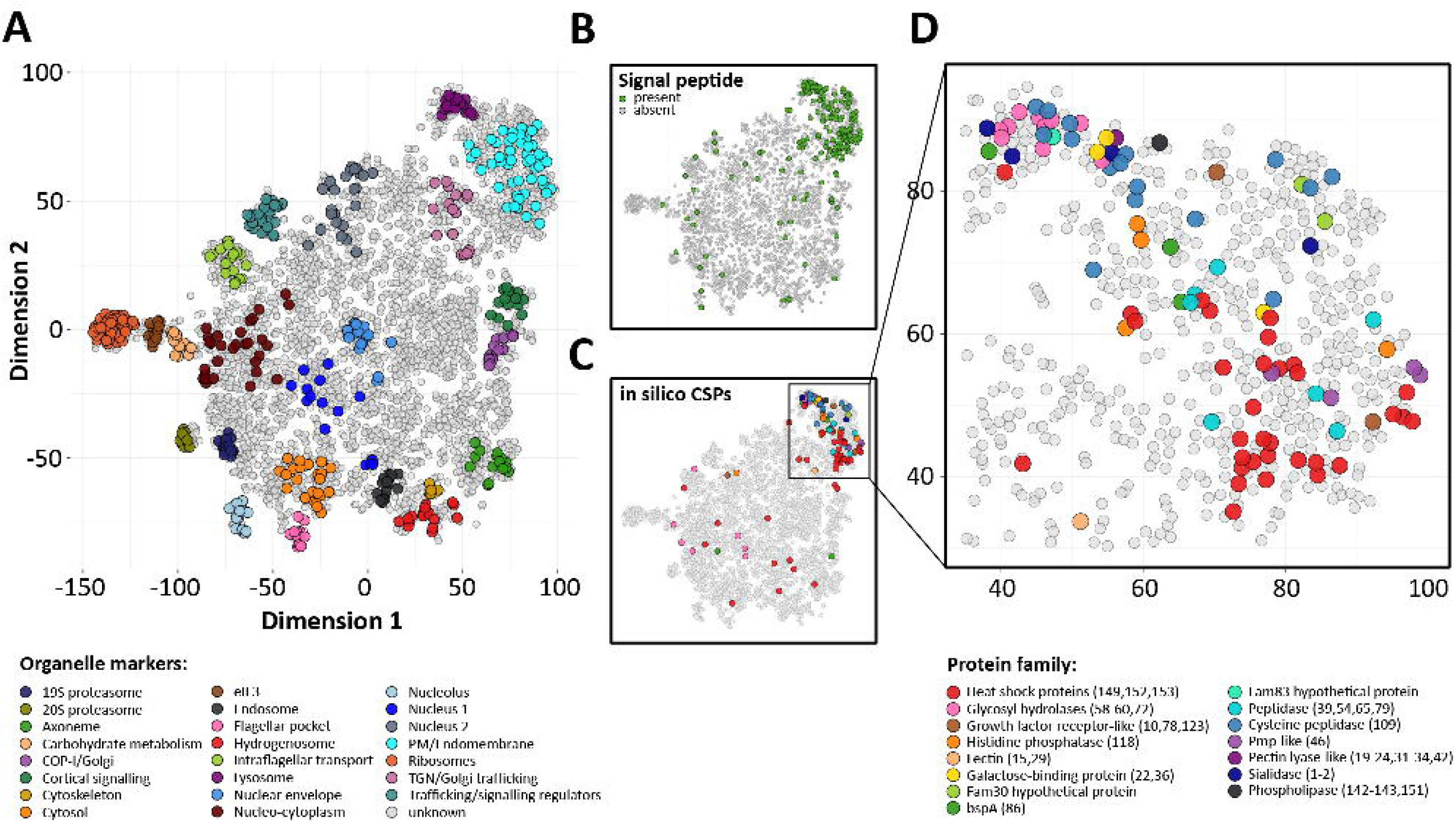
Subcellular spatial proteomics validates the predicted *T. foetus* (strain Belfast) cell surface proteome. Subcellular fractionation profiles were generated for *T. foetus* trophozoites using two complementary, label-free (DIA) approaches, differential centrifugation-based LOPIT (LOPIT-dc) and density gradient-based LOPIT (dLOPIT) and combined into a single dataset of 3,470 quantified proteins. Fractionation profiles were visualised in two dimensions by t-distributed stochastic neighbour embedding (tSNE). **A.** tSNE of all 3,470 proteins, coloured according to curated organelle marker proteins; note the position of proteins localised to the plasma membrane and endomembrane (turquoise) and lysosome (dark purple). Unmarked proteins are shown in grey. **B.** The same tSNE embedding with 1,067 predicted signal peptide-containing proteins highlighted in green. **C.** The same tSNE embedding with protein families from isCSP (Figure 1) coloured by category, as indicated in the key. Non-marker proteins are shown in grey. **D.** Expanded view of inset shown in C. that contains marker clusters localising to the plasma membrane/endomembrane, lysosome and TGN/Golgi trafficking.

We then asked what the distribution of the isCSPs was across our subcellular spatial map (Figure 2C). Of the CSP family proteins quantified, most fell within the plasma membrane/endomembrane region (Figure 2C). This corroborates their assignment as surface or secreted antigens. Of the 219 quantified in the combined dataset, 171 (78%) localised to the secretory region, consistent with trafficking through the canonical secretory pathway (expanded in Figure 2D).

Having confirmed a suite of conserved and species-specific surface proteins, we assumed that a good antigen for therapeutic or diagnostic purposes would be consistently abundant across parasite strains, individual cells and environmental conditions. We then examined how these potential antigens are expressed using transcriptomics.

### In vitro cell surface antigen expression in response to host cells

We first produced a transcriptome through RNA-seq analysis of in vitro trophozoite cell culture for *T. foetus* strain Belfast. This included 24,518 transcripts or 91% of annotated protein-coding genes, the most abundant of which were elongation factors (KHU34_012563), metabolic enzymes and cytoskeletal proteins (see Data file 3). Cell surface proteins compared well with these, for example, a growth factor-like protein (KHU34_026830, Fam78) was the second most abundant transcript, while cysteine peptidases (Fam109) ranked fourth (KHU34_013607) and eleventh (KHU34_012362). Overall, 1381/1455 (95.5%) of isCSP sequences were transcribed, and constituted 16.8% (41/245) of the top 1% most abundant transcripts; this is significantly more than expected given that they comprise 5.6% (1381/24518) of all transcripts (z= 7.46, p<0.0001).

We reasoned that antigenic proteins would be prominent at the host-parasite interface and upregulated in the presence of mammalian cells. To identify transcripts that were induced by mammalian cell interaction, we compared transcript abundance in axenic, in vitro cell culture with the same trophozoites co-cultured with mammalian epithelial cells to determine which transcripts were significantly more abundant in the latter condition (Data file 3).

Figure S2 maps the observed fold change of isCSP transcripts in this experiment on to the isCSP network, while the functional terms that were enriched among these transcripts are listed in Data file 3. 2,526 transcripts were significantly more abundant in mammalian cell co-culture, which were enriched for *carbohydrate metabolism* (81 genes, p_adj_ = 5.02^-17^). This was due to the upregulation of transcripts encoding glycolytic enzymes, for instance, malic enzyme (KHU34_026616; log_2_FC = 6.50) and succinate-CoA synthase (KHU34_026615; log_2_FC = −6.07). Upregulated transcripts were also enriched for isCSP sequences (9.4% vs 5.6% of all transcripts, z=7.64, p<0.0001) and these included pmp-like proteins (Fam46), growth factor receptor-like proteins (Fam10), glycosyl hydrolases (Fam 111 and Fam127) and pectin lyase-like proteins (Fam 133). Host cell coculture also led to downregulation of 3,837 transcripts (Data file 3), including diverse protein kinases and *myb*-like transcription factors perhaps involved in regulating gene expression (see Figure S2). Myb proteins function as sequence-specific transcription factors in *T. vaginalis*, regulating gene expression in response to environmental cues such as iron availability (Hsu et al. 2009).

Cysteine peptidases are generally among the most abundant sequences in *T. foetus* transcriptomes, although there are consistent differences in catalytic activity among paralogs (North et al. 1990), and consistent preferences for some family members over others (Mallinson et al. 1995). Here, although some genes are strongly downregulated in response to mammalian cell co-culture, for example KHU34_014486 (log_2_FC = −9.2), KHU34_009289 (log_2_FC = −8.2) and KHU34_00284 (log_2_FC = −7.9), these are all poorly expressed overall and most cysteine peptidases are more abundant in the presence of mammalian cells, 26 transcripts significantly so. The most abundant cysteine peptidase transcript belongs to KHU34_013607 (log_2_FC = −3.3), orthologous with ‘CP8’, the most abundant cysteine peptidase in multiple previous *T. foetus* transcriptomes [Huang et al. 2013; Morin-Adeline et al. 2015].

Overall, the in vitro transcriptome indicates that when *T. foetus* cells contact mammalian epithelial cells, they experience a general increase in metabolic and growth rates and a substantial adjustment to gene expression, the targets of which are unclear. At the parasite cell surface, there is upregulation of some pmp-like proteins and secreted hydrolytic enzymes (e.g. Fam109, Fam111, Fam133), but many genes encoding trichomonad-specific surface proteins (e.g. bspA, Fam38, 78, 81, 83) are suppressed, possibly because expression is restricted to a few preferred paralogs upon host contact, having been more loosely regulated in the absence of host cells.

### In vivo transcriptomics of *T. foetus* surface antigens in a calf model

While exposure to mammalian epithelial cells appears to result in the induction of certain cell surface-bound proteins, there is considerable potential for artifact since in vitro cell culture may not provide much of the stimulus required for authentic gene expression. Therefore, we examined the in vivo transcriptome of *T. foetus* (strain IA-1) trophozoites using a calf infection model that we have developed, which faithfully replicates the interaction between trichomonad and host mucosa (Martin et al. 2025). Figure 3 maps in vivo transcript abundance on to the isCSP network. Note that these values are averages of two replicate experiments and there was a strong, positive correlation between the two replicates (ρ = 0.96, n = 24,749). The in vivo transcriptome contained 25,519 distinct sequences (94.8% of annotated protein-coding genes), of which 1439 were putatively cell-surface expressed (i.e. 99.6% of isCSP sequences). There is a strong positive correlation (ρ = 0.81, n = 24,592) between in vitro and in vivo transcript abundance indicating that for former is a realistic reflection of gene expression, and hence, the dominant transcripts in vivo are much the same as described above (Data File 4). Moreover, pmp-like proteins (Fam46) were generally upregulated in mammalian cell co-culture (above) were very abundant in absolute terms in vivo, while Fam38 and Fam86 (bspA) transcripts that were downregulated in co-culture were only modestly expressed in vivo. The most abundant isCSP transcript in vitro, the cysteine peptidase KHU34_013607, was the second-most abundant transcript in vivo. In general, cysteine peptidases are again the most abundant isCSP transcripts (although transcripts for other peptidases are also very common).

**Figure 3.**
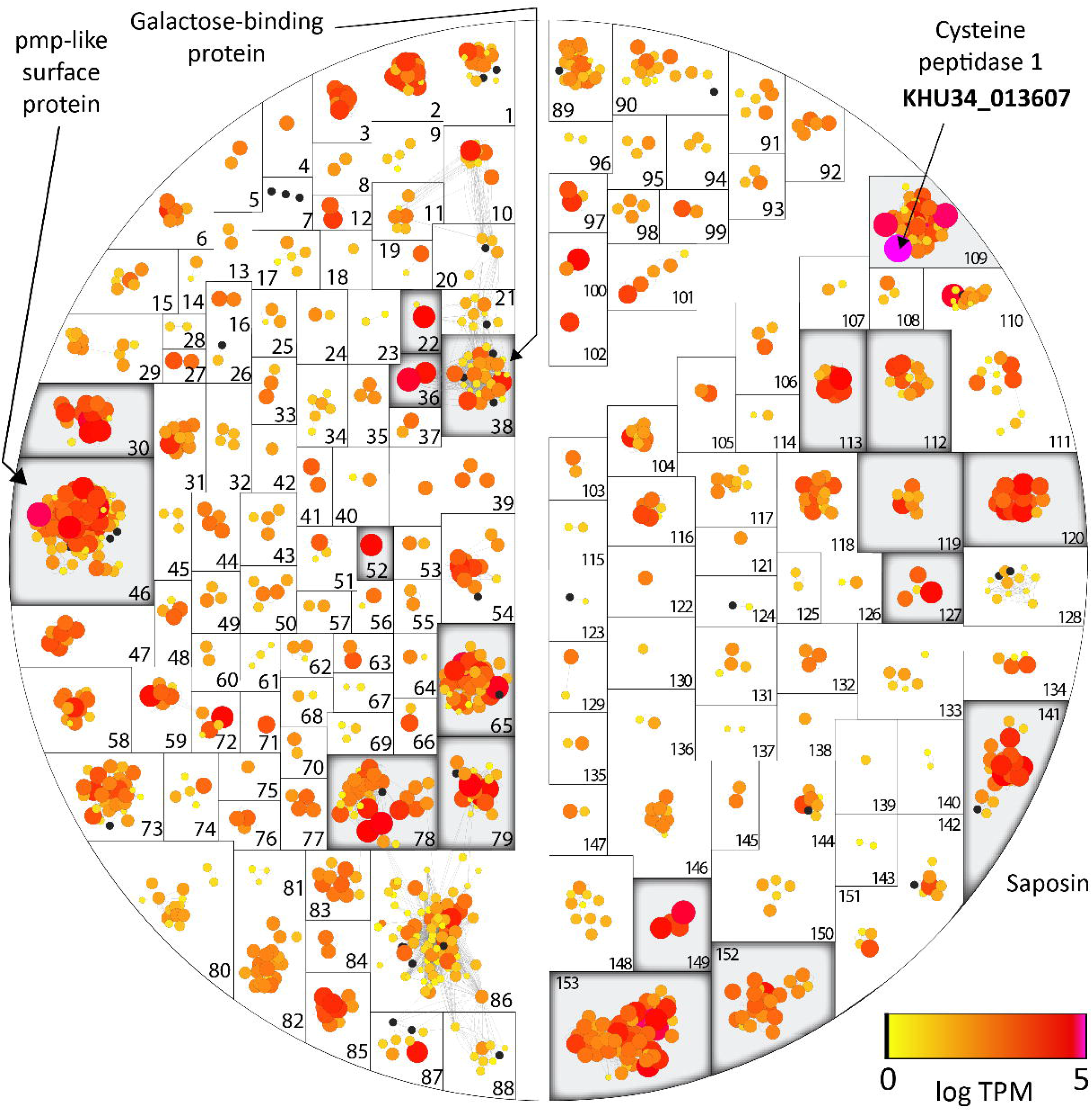
Transcript abundance of *T. foetus* (strain IA-1) putative cell surface genes. Transcript abundance estimated by Kallisto from RNA-seq data generated from trophozoites recovered from an experimental infection in a calf model. measured by is overlaid on isCSP gene family network. Genes with notably high expression values are highlighted.

Together, the in vitro and in vivo transcriptomes indicate that the most prominent proteins at the *T. foetus* cell surface belong to several protease families, diverse chaperones, and trichomonad-specific transmembrane glycoproteins such as pmp-like proteins. These proteins are encoded by families of often quite similar paralogous genes that might be expressed cooperatively, or as alternatives. Yet the transcriptomes also show that the parasites consistently favour the expression of a specific cysteine protease (i.e. KHU34_013607), subtilisin (i.e. KHU34_013408), metalloprotease e (i.e. KHU34_021623) and galactosidase (i.e. KHU34_023059) genes, despite the many plausible alternative genes in the genome. This indicates that there are functional differences within gene families and cells are ‘hard-wired’ to express certain paralogs, even across diverse conditions. However, this conclusion is based on measurements of bulk cell cultures; it is possible that individual cells display greater variation in the expression of alternative paralogs.

### Single-cell RNAseq shows that highly abundant transcripts are uniformly expressed across cells

Physiological variation is widespread within parasite cultures, for example, cytotoxicity of trichomonad subpopulations varies in proportion to the activity of extracellular proteases (Rocha-Azevedo et al. 2005). Therefore, to determine if the high abundance of certain transcripts is due to constitutive expression in all cells, as opposed to strong upregulation in only some cells, we carried out scRNA-seq on six in vitro cell cultures of *T. foetus* (Belfast) trophozoites. Three cultures were axenic and another three were co-cultures of parasites and mammalian epithelial cells (as above). Transcript abundance was measured in 5544 cells (Data file 5), which were arranged optimally into 14 clusters (Figure S3). The presence or absence of host cells is a useful discriminator for cellular variation; six clusters comprised cells from co-cultures only (i.e. 2,4,5,7,10 and 13; Figure S3D), while four included axenic cells only (i.e. 0, 6, 8 and 11). The remaining four clusters (1,3,9 and 12) included cells from both culture types. However, there is no obvious functional signature among genes differentially expressed by these cell populations (see Figure S3 legend).

Across all cells, mean transcript abundance is broadly proportional with the number of non-zero cells (Figure S3B), indicating that high abundance derives primarily from high prevalence. This relationship is maintained when prevalence is correlated with in vivo abundance of isCSP transcripts, albeit with much greater variance (R^2^=0.485; Figure S3C). Yet there are situations where cell populations may be seen clearly expressing alternative paralogs from the same isCSP family. Figure S4 shows the expression of the most abundant transcripts from Fam46, Fam38 and Fam86. In all three cases, there are dominant transcripts that are not only most abundant (i.e. detectable in greater copies) but also most prevalent (i.e. found in a larger proportion of cells).

Several Fam46 genes are expressed strongly; the three most abundant transcripts are shown in Figure S4 and each is abundant in all clusters, although perhaps most strongly in clusters 1, 5 and 11. This indicates that *T. foetus* cells express multiple pmp-like genes simultaneously; the genes shown are expressed consistently strongly, while other genes are expressed at lower levels. In contrast, Fam38 transcripts have generally low abundance and are undetected in most cells, except for two genes (KHU34_023059 and KHU34_004038), which are expressed in all clusters. It may be that Fam38 transcripts are too rare to be accurately quantified in single cells but, even so, specific paralogs appear to be constitutively expressed, while other family members may be switched on in specific circumstances, for example KHU34_023021 is only found in cells of clusters 6 and 11.

The most abundant Fam86 (bspA) transcript is from KHU34_006400; this bspA transcript is the only one found expressed in all clusters. Other bspA transcripts are abundant also but their expression is more discriminatory; KHU34_006400 is expressed by cells in clusters 0, 2-4 and 9, while KHU34_007128 is expressed in clusters 2-5, 9 and 10. Unlike Fam46 and Fam38 that have specific, dominant paralogs that are constitutively expressed, total bspA expression appears to emerge from the combination of different high abundance transcripts in diverse, cell-specific combinations.

The trend across the whole transcriptome reproduces what is clear for the examples in Figure S4. In all but seven of 134 isCSP families, the most abundant transcript across all cells is also the most prevalent, reflected in the general linear relationship between log abundance and log prevalence across isCSP genes (Figure S3C). Thus, although *T. foetus* cell surface antigens occur in families, in most cases, (though not bspA), most transcripts are provided by just one or two dominant genes whose identity remain consistent across conditions and genetic background.

### Strain polymorphism is greatest among *T. foetus*-specific membrane-bound proteins

Population variation among *T. foetus* strains has only been examined in relation to different host usage (Slapeta et al. 2012; Pedraza-Díaz et al. 2019; Dąbrowska et al. 2020) but this indicates that strains may display considerable genetic polymorphism. To be suitable as a universal diagnostic or vaccine target for *T. foetus*, an antigen should have a consistent structure in all strains. To examine this, we re-sequenced the genomes of four additional *T. foetus* strains (BP4, DK2, KV1 and UT) from disparate locations (see Methods) and combined these with the reference genomes to infer all SNPs. We counted the number of non-synonymous SNPs in each isCSP gene to infer the level of polymorphism in each protein (Data file 6). Figure S5 shows the number of non-synonymous SNPs mapped onto the isCSP network.

68% of isCSP genes (858/1258) and 42% of isCSP families (65/153) display a very low level of amino acid polymorphism, defined as zero or one non-synonymous SNPs across the six genomes examined here. Thus, most cell surface proteins, whether membrane bound like nucleoside phosphatase (Fam6) and acyltransferase (Fam73) or secreted like glycosyl hydrolases (Fam 120) or heat shock proteins (Fam153), are largely structurally invariant across our strain sample. Figure S5 shows clearly that polymorphism is concentrated in specific families of type 1 transmembrane protein that are otherwise prominent antigens, including bspA (Fam86), metalloprotease (Fam79), subtilisin (Fam65) pmp-like proteins (Fam46) and *T. foetus*-specific proteins containing a galactose-binding domain (Fam38), and its relative Fam21. These families may be routinely exposed to host immunity, which might select for greater polymorphism.

However, some isCSP families that may be similarly exposed, for example cysteine peptidase (Fam109) and metalloprotease (Fam54), follow the general pattern of good conservation. Indeed, even among polymorphic families there are specific genes that are well conserved. For example, among Fam38, KHU34_024607 (81 non-synonymous SNPs) and KHU34_023060 (44 non-synonymous SNPs) contain substantial polymorphism but the gene encoding the predominant transcript in this family (KHU34_023059) is well conserved (only one non-synonymous SNP).

### Targeted immunoassay of *T. foetus* surface antigens

After examining the diversity and abundance of potential *T. foetus* surface antigens, we next investigated their immunogenicity in natural bovine hosts. We designed a microarray containing 11,274 peptides comprising 50 different transmembrane proteins predicted to have both signal peptide and a predominantly extracellular topology. None of these antigens displayed more than one non-synonymous SNP across all parasite strains investigated above. The peptide microarray was incubated with the secondary and control antibodies to analyse background interactions that could interfere with the main assays. We observed only weak background interactions of the secondary antibody with peptides sharing the common core motif DExDYS (see Data file 7) that were accounted for in the subsequent analysis. Staining with the anti-HA control antibody produced a well-defined HA control spot pattern, validating the overall peptide microarray integrity and assay performance.

The microarray was assayed with pre- and post-infection serum from bovines experimentally infected with *T. foetus* (strain IA-1), as well as an additional negative control serum from UK cattle that were assumed to be naïve to the parasite. The difference in response intensity after antibody binding between pre- and post-sera was measured to identify epitopes and antigens that were consistently recognised by host IgG antibodies (Data file 7). A subset of significant epitopes was identified; each of these epitopes showed an increase in luminescence after infection in all four replicate infection assays, and a negative control luminescence that was smaller than pre-infection measurement. The difference in luminescence intensity between pre- and post-infection samples of these significant epitopes (n = 1525) ranged from 6.7 to 13,279 and is plotted against the negative control response in Figure S6. The strongest responses are highlighted; these implicate 29 epitopes from 14 proteins where the difference in luminescence intensity values between pre- and post-infection is >2,000.

Figure S6 shows that the most immunogenic protein is a metalloprotease, KHU34_026285 (Fam54), which has 27 significant epitopes, although the most immunogenic of these also display relatively strong responses in negative controls. Other consistent immunogens include a sialidase, KHU34_010494 (Fam2, 35 epitopes), two secreted glycosyl hydrolases, KHU34_012942 (Fam113, 25 epitopes) and KHU34_004427 (Fam120, 44 epitopes). The most prominent antigen in Figure S6, with nine significant epitopes >2,000 and a further 65 in the significant subset, is the Fam38 protein KHU34_023059. Note that many of these epitopes overlap and cross-react with related Fam38 sequences (KHU34_023058 and KHU34_023061).

After integrating the transcript and protein expression, polymorphism and immunogenicity of isCSP genes, we arrived at a select group of 16 genes encoding proteins that combine the properties required in a useful surface antigen for diagnosis and possibly vaccination (Figure 4). We then examined two of these families in detail, *T. foetus*-specific transmembrane proteins (Fam38) and secreted cysteine peptidases (Fam109).

**Figure 4.**
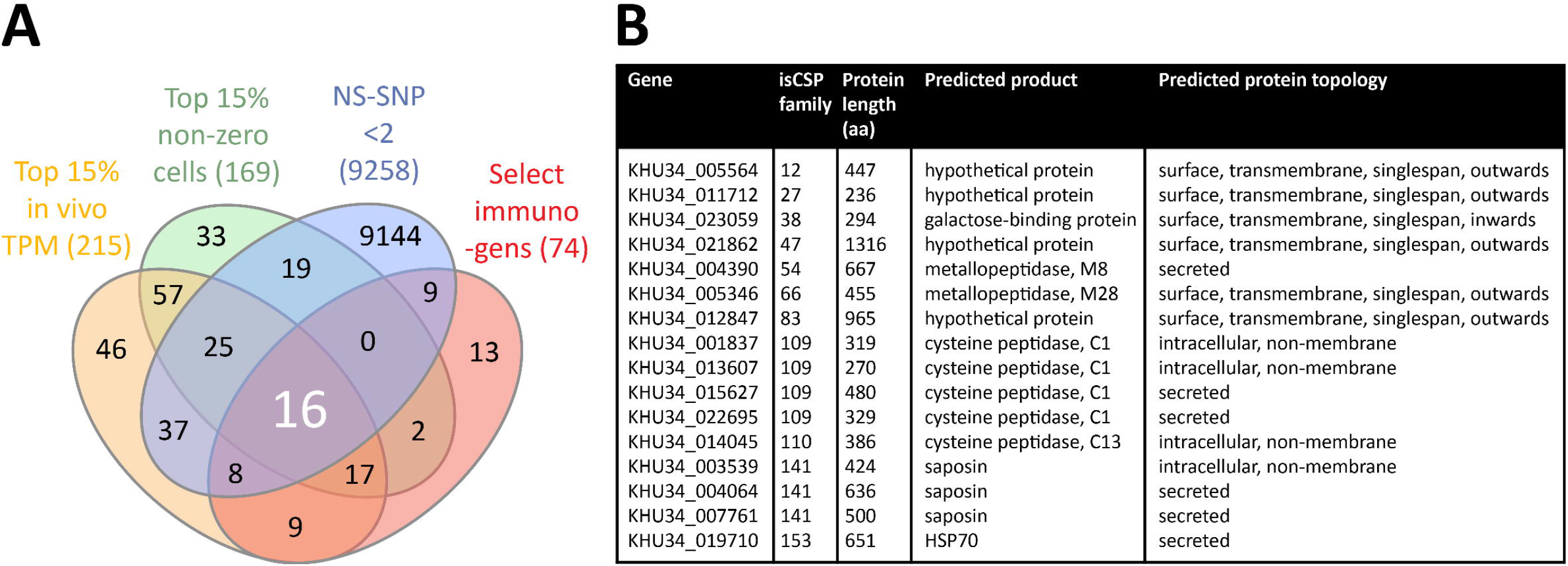
Most promising *T. foetus* diagnostic antigens. **A.** Venn diagram integrating isCSP genes with low polymorphism (<2 non-synonymous SNPs; n=9258), high transcript prevalence across single cells (top 10% transcripts ranked by number of non-zero cells; n=114), high in vivo transcript abundance (top 10% transcripts ranked by TPM; n=143) and immunogenicity (significant immunogens, as defined in text). **B.** Table showing 16 antigen genes that satisfy all criteria.

### Fam38 encodes *T. foetus*-specific immunogenic antigens that are membrane-bound galactose-binding proteins

One family of *T. foetus*-specific, type 1 transmembrane proteins (Fam38) stands out as being both consistently immunogenic and strongly expressed. Although some family members are also highly polymorphic, the more abundant and immunogenic paralogs are structurally uniform (see above). Figure 5A describes the Fam38 phylogeny and relates this to protein secondary structure, summarising the transcriptomic and population genetic data we have assembled here. Most Fam38 proteins are around 550 amino acids in length and predominantly extracellular. They consist of an N-terminal galactose-binding domain (IPR008979) related to bacterial, CBM32 domain-containing proteins (Ndeh et al. 2025) and a transmembrane domain towards the C-terminal, linked by a repetitive (ExE) repeat region. The C-terminus is relatively short and predicted to be intracellular. A minority of family members contain multiple galactose-binding domains, and the whole family appears to be related to other sequences that combine the galactose-binding domain with pectin lyase domains (e.g. Fam21).

**Figure 5.**
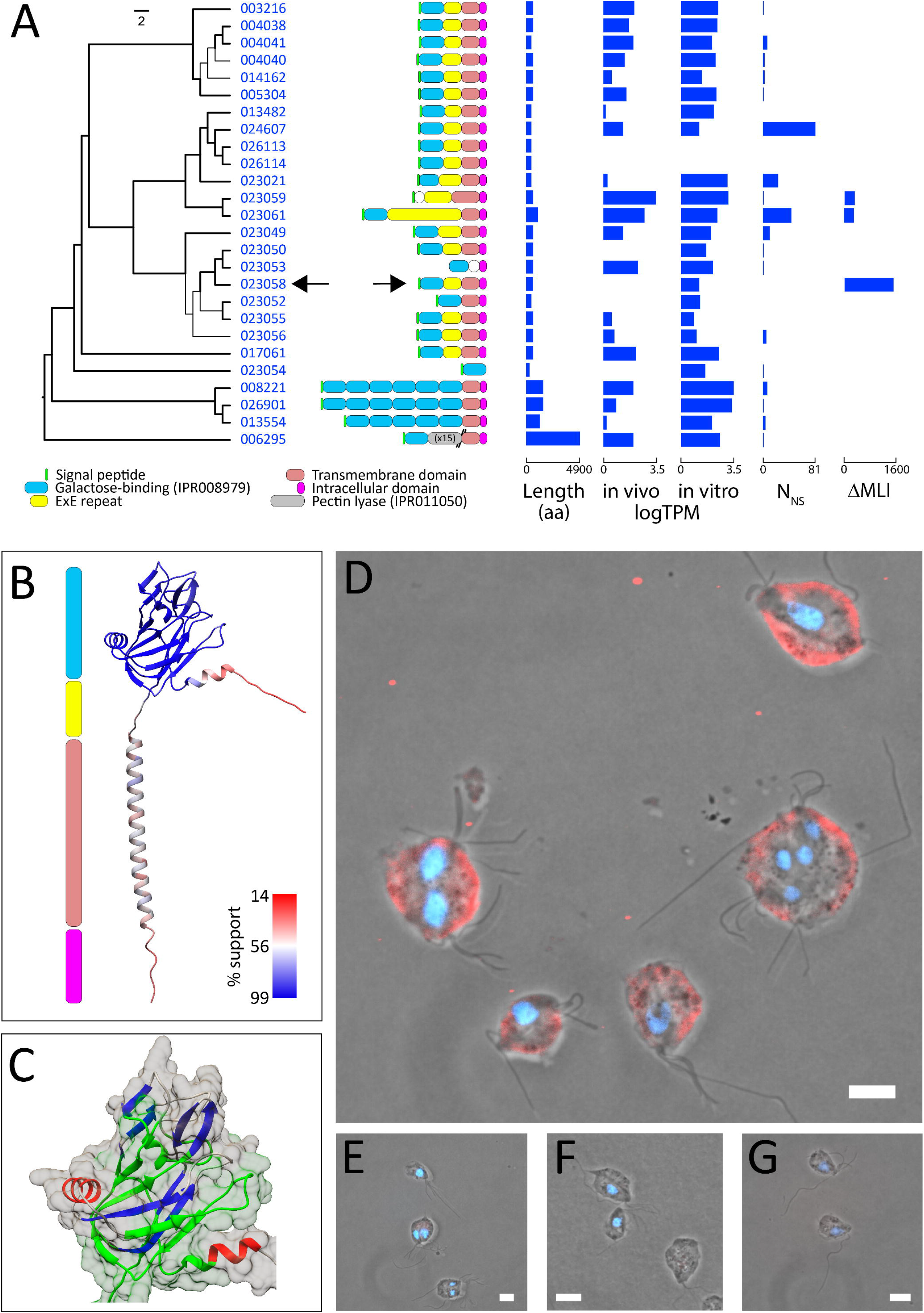
Expression and immunogenicity of a *T. foetus* surface galactose-binding protein family (Fam38). **A.** Maximum likelihood phylogeny of 26 Fam38 protein sequences annotated in the *T. foetus* (strain Belfast) genome sequence. Thick branches are supported with branch support values (i.e. bootstrap values/likelihood ratio test) greater than 75. *T. foetus* gene identifiers have the KHU34_ prefix removed. Each is linked to six features (from left to right; a cartoon of protein domains, protein length, *in vivo* expression level (log_10_ TPM; see Data File 4), *in vitro* expression level, number of non-synonymous amino acid substitutions (N_NS_) and difference in mean luminescence intensity (ΔMLI). Measures relating to KHU34_023058 are indicated with an arrow. **B.** Alphafold model of KHU34_023058 tertiary structure showing percentage confidence, with corresponding protein domains illustrated on the left as in A. **C.** Predicted antigen epitopes (green) mapped to the high-confidence Alphafold model of the galactose-binding domain, also showing helices (red) and coils (blue). **D.** Confocal immunofluorescent microscopy of surface localisation of KHU34_023058 (red); DNA is labelled with Hoescht (blue). **E.** Hoescht and primary antibody only. **F.** Hoescht and secondary antibody only. Scale bar = 10 µm. **G.** Hoescht Dye only.

Figure 5B shows the Alphafold tertiary structure for KHU34_023058 where only the globular, galactose-binding domain is a robustly predicted. Much of this extracellular globular domain is immunogenic. Figure 5C shows the positions of predicted epitopes that, together, amount to 286/534 amino acids (53.5%) of the total protein length.

We used immunofluorescent microscopy to confirm the surface localisation of KHU34_023058. In vitro *T. foetus* trophozoites were fixed and incubated with a his-tagged primary rabbit antibody raised against the galactose-binding domain, together with a secondary anti-rabbit antibody and nucleic acid stain. Samples incubated with both antibodies showed red fluorescence localised to the surface of fixed *T. foetus* cells (Figure 5D). As cells were not permeabilised prior to staining, this signal is consistent with surface binding by anti-Fam38 antibodies. No red fluorescence signal was observed in negative controls that lacked one (Figure 5E, F) or both antibodies (Figure 5G).

### A cysteine peptidase epitope presents a reliable *T. foetus* biomarker

Cysteine peptidases (Fam109 and Fam110), and especially KHU34_013607, are among the most abundant of *T. foetus* transcripts in vivo. This is consistent with previous studies that show cysteine peptidases to be highly abundant and represent virulence factors in diverse trichomonads (Mallinson et al. 1995; Singh et al. 2005; De Jesus et al. 2009; Ramon-Luing et al. 2011; Amin et al. 2012; Tolbert et al. 2014; Gould etal. 2017b; Miranda-Ozuna et al. 2019). They are implicated in diverse roles in invasion of the mucous layer, cytoadherence, cytotoxicity, haemolysis, and immune evasion (reviewed by Hernández et al. 2014).

Our scRNA-seq analysis identifies a particular gene among the various cysteine peptidases that accounts for their high abundance (Figure 6B). Fam109 has a clear, dominant transcript (KHU34_013607) that is both 81% more abundant and 14% more prevalent than the next most prevalent paralog (KHU34_007757). However, variation among clusters with respect to cysteine peptidase expression occurs, suggesting that they do respond to physiological state, for example, the second most abundant cysteine peptidase (KHU34_019390) is particularly abundant in cluster 0 (axenic trophozoites) only but poorly expressed overall and absent from >50% cells.

**Figure 6.**
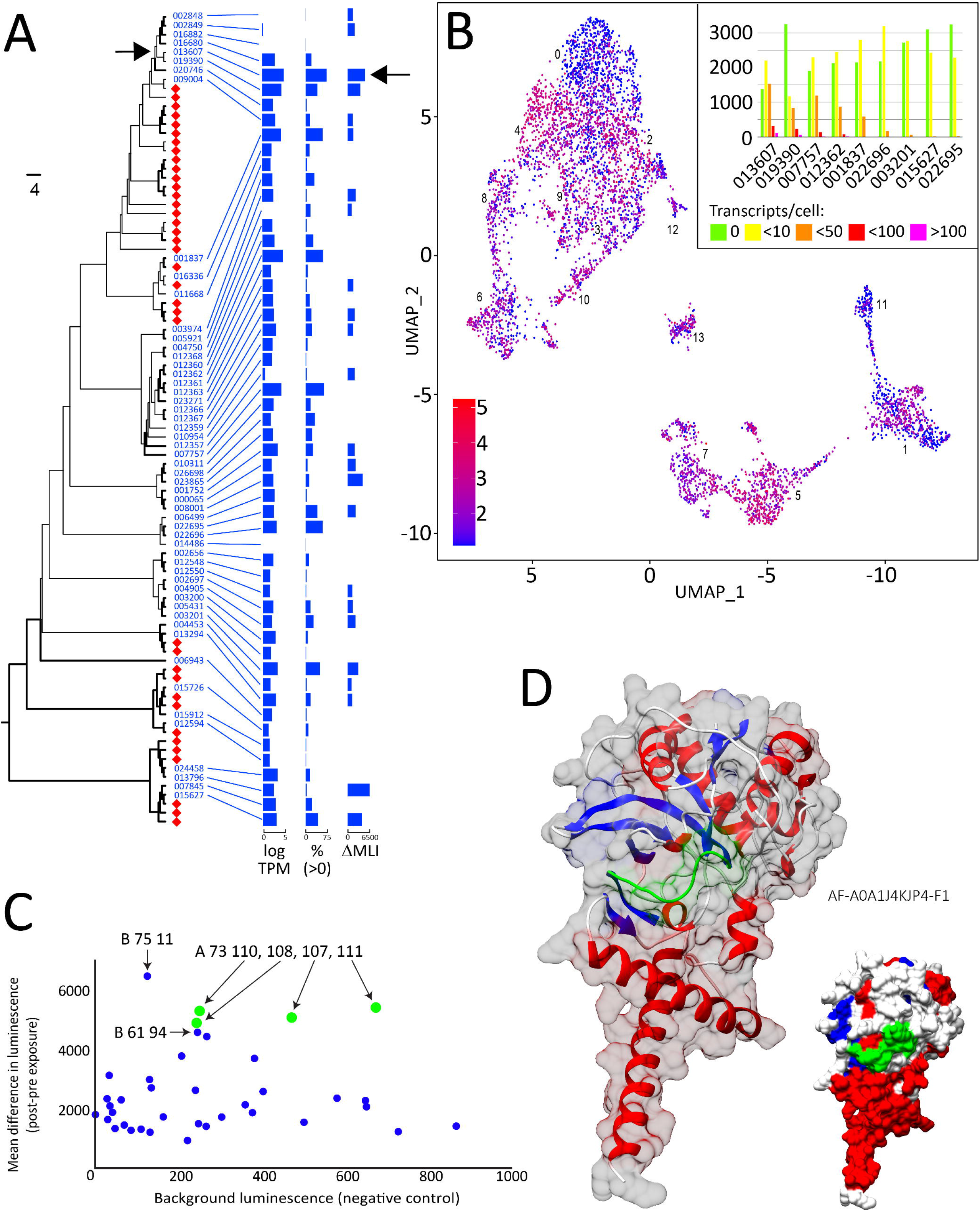
Expression and immunogenicity of *T. foetus* (strain Belfast) cysteine peptidase (CP; Fam109). **A.** Maximum likelihood phylogeny of CP protein sequences from *T. foetus* and *T. vaginalis* (red diamonds). Thick branches denote branch support values (i.e. bootstrap values/likelihood ratio test) greater than 75. *T. foetus* genes are linked to three measures (from left to right: *in vivo* expression level (log_10_ TPM); percentage of cells with expressed transcripts (%); difference in mean luminescence intensity (ΔMLI)). Measures relating to KHU34_013607 are indicated with an arrow. **B.** Cell clusters identified across all scRNA-seq data are shaded by KHU34_013607 transcript abundance. A bar chart (inset) shows the number of transcripts per cell for the nine most abundant CP transcripts. **C.** Scatterplot of mean pre- and post-exposure luminescence from CP peptides in the microarray (significant responses only); KHU34_013607 peptides are shaded green. **D.** Alphafold models of KHU34_013607 showing helices (red) and coils (blue) beneath a transparent protein surface. A solid surface model is shown at right; significant epitopes belong to a coil region shaded green.

The first peptide microarray described above included only two cysteine peptidases (and not KHU34_013607) and so did not provide much evidence for the immunogenicity of the whole family. To address this, we designed a second microarray containing 9,027 peptides from almost all (53/57) Fam109 cysteine peptidases in the *T. foetus* genome. Data File 8 contains luminescence intensity values for all cysteine peptidase peptides when assayed with sera from infected animals. Figure 6A shows how transcript abundance and immunogenicity identified by the microarray relates to the phylogeny of cysteine peptidase C1 protein sequences.

The microarray was assayed as before, with pre- and post-infection serum from four different animals, experimentally infected with *T. foetus* (IA-1) trophozoites, and with a negative control of serum from naïve UK cattle. Array responses were first filtered to remove spots that were bound by the secondary antibody (n=2,203). We then removed spots that gave a negative or zero response in any animal, i.e. failed to increase in intensity after infection or failed to respond (n=4,666). Many spots showing the strongest post-infection values also responded strongly before infection, and there was a generally high frequency of pre-infection recognition across the array. Therefore, for the remaining 1,978 peptides, we selected those that combined a large response after infection (>2,000 a.u.) with a relatively small response before infection (i.e. <1,500 a.u.). In this way, we focused on 48 peptides that elicited authentic responses to *T. foetus* infection but had the lowest intrinsic immunogenicity. These were cross-checked with negative controls and ten peptides were removed because the control response was greater than the mean pre-infection value. All epitopes were compared to NCBI GenBank using BLASTp to check for significant similarity to other organisms. Two epitopes (A 29 62, A 35 5) had a substantial match (>90% identity and coverage) to other organisms (fish, fungi respectively) but other peptides did not; however, they could match other trichomonads that are not currently in the database.

38 epitopes that met the inclusion criteria were identified in 24 different Fam109 cysteine peptidases (Figure 6C). Two epitopes belong to a gene (KHU34_002848, KHU34_005921) whose transcription has not been observed, while 24 transcripts that are expressed produced no significant epitopes. In fact, a few transcripts stand out for having epitopes that respond particularly strongly after infection but not before. Peptide B 75 11 belongs to KHU34_013796 and showed the greatest increase in response after infection but the gene showed only modest expression. Peptide B 61 94, belonging to KHU34_015627, also showed a strong response and is a more abundant transcript. However, four overlapping peptides from KHU34_013607 (A 73 107, 108, 110, 111) provide the most compelling epitope because they combine a consistent immunogenicity with the highest transcript abundance in all conditions. The position of this epitope in the predicted protein tertiary structure is shown in Figure 6D.

## Conclusion

The surface architectures of pathogen cells are adapted for sensing and manipulating their host environment to promote pathogen growth and transmission. The holistic picture of *T. foetus* surface proteins we present reflects this fundamental role in that there are conserved genes for nutrient acquisition, host adhesion and environmental sensing, such as glycoside hydrolases (13 families), which aid in colonising and exploiting the mucosal epithelium niche, as well as diverse surface receptors that likely transduce environmental signals to inside the cell (e.g. Fam10, 80, 89), Other features directly manipulate host effectors, such as pmp and bspA-like genes (Fam46, 86), that could mediate adhesion, immune evasion and pathogenesis (Handrich et al. 2019). Having compared *T. vaginalis* and *T. foetus*, our analysis indicates that these genes are features of the ‘typical’ trichomonad cell surface. We have shown that some elements of this conserved architecture, such as the highly expressed secreted cysteine protease (Fam109), represent robust and predictable antigens that could be exploited in new vaccines that improve on the current limited formulation. Conversely, 45% of *T. foetus* isCSP genes are not found in *T. vaginalis*. We have shown that these, most notably a highly immunogenic transmembrane protein (Fam38), could be exploited to detect and remove *T. foetus*-infected livestock using a single diagnostic marker. Equipped with a comprehensive knowledge of the *T. foetus* antigen repertoire, there are now new avenues to control and possibly eradicate bovine trichomonosis.

## Methods

### Cell culture

*Tritrichomonas foetus* (strain Belfast) was obtained from an infected animal in Belfast (U.K.) in 1938 (Kerr & Robertson 1941) and is maintained by the American Type Culture Collection (ATCC30166). This strain, as well as others required for population genetic analysis (see below) were grown at 37 °C in 15ml tubes containing Diamond media (Fouts & Kraus 1980) to an approximate density of 5×10^6^ per ml.

### *T. foetus* (Belfast) genome sequencing, assembly and annotation

DNA sequencing for *T. foetus* strain Belfast was carried out on the PacBio RSII and Illumina HiSeq platforms. 375,401 PacBio filtered subreads ≥1 kb in length, representing 4.63 Gbases of data, were used for genome assembly using Canu (Koren et al, 2017), assuming a genome size of 161 MB estimated from kmer frequencies by Jellyfish (Marcais & Kingsford 2011).

Prior to gene prediction, the assembly was masked for repeat sequences. Repeat models were generated using Red (Girgis, 2015). These repeats were used as BLASTX queries against the swiss-prot/uniprot database of curated proteins. Sequences that significantly matched with any protein and the flanking 50bp were removed from the repeat models using ProtExcluder (Campbell et al, 2014). Filtered repeat models were used to mask the 50.7% of the genome using RepeatMasker.

RNAseq data were generated from *T. foetus* cell cultures under diverse growth conditions to identify a training set for gene prediction. Whole cell RNA was generated from *T. foetus* cell cultures at a range of temperatures, pH and oxygen exposure and sequenced using a NEB directional Ultra II RNA kit on the Illumina HiSeq platform. Reads were aligned to the Belfast strain genome assembly using HISAT2 (Kim et al., 2019), using the forward-strand option. Alignments were filtered to retain reads with a mapping quality (MAPQ) score ≥40 and the proportion of aligned and unaligned reads was calculated using SAMtools (Li et al, 2009). After applying the Funannotate clean command to collapse any duplicate sequences likely to be assembly errors, genes were predicted with AUGUSTUS Stanke et al, 2006), Snap (Korf, 2004), GlimmerHMM (Marjoros et al, 2004) and PASA (Haas et al, 2003), using RNA evidence to train ab-initio gene predictors and executed within Funannotate (Palmer & Stajich 2020). Predictions from each tool were collated and filtered by the Funannotate evidence modeller (EVM) to yield a final set of genes. Gene models were updated to estimate and add UTRs to gene models where possible and in some cases, split genes, based on RNA evidence. This was carried out using the funannotate update command. This produced a final set of 26,595 protein coding genes, 3,803 which were updated with UTR evidence.

Genes were annotated using funannotate, employing the Eggnog-mapper, uniprot MEROPS and INTERPRO to generate functional predictions where possible. Genome annotations for this *T. foetus* assembly and the *Trichomonas vaginalis* reference genome (G3, TrichDB v60) were compared to examine differences in the allocation of annotated genes to Cluster of Orthologous Gene (COG) functional categories and the mapping of KEGG orthology (KO) terms to genes. To examine the possible roles of species-specific KO terms, these were allocated to BRITE functional categories; the frequencies of each category among species-specific KO terms relative to all KO terms were compared with a hypergeometric test to identify BRITE categories that were enriched (overrepresented) among species-specific KO terms. To determine the relative numbers of conserved and species-specific genes, an Orthofinder [Emms & Kelly 2019] analysis was conducted on *T. foetus* (Belfast) and *T. vaginalis* genes, as well as genes from a feline genetically distinct *T. foetu*s strain (Dabrowska et al. 2020).

### In-silico cell surface proteome

We predicted the *T. foetus* cell-surface proteome and an equivalent sample for *T. vaginalis* proteins to assess the conservation of cell surface-associated proteins among trichomonads. We identified all predicted protein sequences in the *T. foetus* (Belfast) genome sequence with a predicted signal peptide using SignalP [Teufel et al. 2022] (n = 1,067). While an effective method of identifying canonical eukaryotic signal peptides, we recognise that some predictions will be false positives and false negative, in particularly when applied to evolutionarily divergent protists (Teufel et al., 2022). Overall, however, this approach is conservative because it may generate false negatives by excluding authentic secreted or cell-surface proteins for two principal reasons: (i) the presence of divergent canonical signal peptides that are not recognised by current prediction algorithms, particularly in evolutionarily divergent protists; and (ii) secretion or cell-surface localisation through non-canonical pathways that do not involve a conventional N-terminal signal peptide (Nielsen, 2017; Teufel et al., 2022)

To accommodate these possibilities, each sequence with a predicted signal peptide was used as a query to search for potential homologs among all *T. foetus* (Belfast) and *T. vaginalis* (G7) predicted proteins using HMMER [Finn et al. 2011]. These homologs did not necessarily possess predicted signal peptides, transmembrane domains or cell-surface expression. The degree of similarity between query and matched sequences was reflected in the HMMER score; low scores could be caused by non-homologous similarities in amino acid composition or repetitive domains. To exclude these homoplasies, we set a score threshold by creating 100 random, repetitive amino acid sequences using Expasy [Gasteiger et al. 2003] to the same length as 100 random *T. foetus* predicted proteins and used these as HMMER queries. The threshold for inclusion was set above the highest HMMER score obtained using random repetitive queries, i.e. >63.

After removing low scores, pairwise HMMER scores were used to create a network in Cytoscape v3.9.1 (Shannon et al. 2003), applying the perfuse force directed layout. Only sequence groups with at least two genes across *T. foetus* and *T. vaginalis* combined were included. *T. foetus* sequences without any homologs were recorded as singletons (n = 196) but not analysed further. This produced numerous sub-networks corresponding to homology groups, i.e. query proteins with signal peptides and their homologs from *T. foetus* and/or *T. vaginalis*. To exclude obvious errors in cell-surface prediction, we removed sub-networks that mainly contained proteins without predicted signal peptides (i.e. a signal peptide incorrectly attributed to the HMMER query). This excluded known intracellular protein families such as cyclophilin, endomembrane proteins and ubiquitin hydrolase.

For the remaining sub-networks, multiple sequence alignments were created to check the signal peptide prediction and homology match. Where the signal peptide was an annotation error, due to an incorrect start codon for example, the sub-network was removed. Any sequence that could not be aligned with other sequences was placed among the singleton cell surface proteins if a signal peptide was present or was excluded if not. Situations of false HMMER matches occurred when two sequences shared an amino acid repeat and nothing else. For the same reason, it was necessary to split some sub-networks that were connected by repeats (and nothing else), although this happened upon cases where otherwise non-homologous protein families appeared to share homologous domains (e.g. Fam55 and 56).

After removing obvious cases of spurious signal peptides or sequence homology, remaining sub-networks were annotated based on their corresponding Interpro domains. This led to further removals of obviously intracellular proteins; where a protein family is known to be localised within a membrane bound organelle (e.g. thioredoxin, calreticulin), or homology to known cytoplasmic proteins (e.g. Transport protein particle, nuclear pore protein, Shisa). Cases where some or all sequences within a sub-network contained an endoplasmic reticulum retention signal (e.g. glucosyltransferase, disulphide isomerase, BIP-Hsp70) were also removed.

### Spatial proteomics (*T. foetus* Belfast)

*T. foetus* cells were maintained at 37°C in ATCC medium 1886. For experiments, ∼600 ml of culture (4×10⁶ cells/ml) was harvested by centrifugation (500 X g, 10 min), washed in PBS, and resuspended in chilled homogenisation buffer (250 mM sucrose, 2 mM EGTA, 20 mM HEPES, 25 mM KCl, 5 mM MgCl₂, pH 7.4) supplemented with complete EDTA-free protease inhibitor cocktail (Roche). Cells were lysed by nitrogen cavitation (Parr Instruments, model 4639; 1800 psi) and a 500 X g pellet of unbroken cells was re-cavitated; the combined supernatant served as the homogenate (Barylyuk et al. 2020; Chisholm et al. 2026). Two independent fractionation strategies were employed. For density gradient-based fractionation (dLOP), the homogenate was underlaid with a discontinuous iodixanol gradient (15-40% w/v) and ultracentrifuged at ∼100,000 X g for 12 h at 4°C (VTi65.1 rotor, Beckman Coulter); the gradient was collected dropwise into 22-23 fractions and density and protein content were confirmed by refractive index measurement and BCA assay, respectively. For differential centrifugation-based fractionation (LOPdc), sequential centrifugation steps (200-15,000 X g, microcentrifuge) were followed by ultracentrifugation (SW55 rotor) at 17,800, 28,900, and 35,600 rpm to yield pellets 2-10 plus a soluble fraction. Both strategies were performed as described previously (Barylyuk et al. 2020; Guérin et al. 2023; Moloney et al. 2023; Chisholm et al. 2026) with modifications. LOPdc pellets were solubilised in 50 mM HEPES, 8 M urea, 0.2% SDS and sonicated (Bioruptor Plus, 4 X 5 min, high power); dLOP fractions were volume-equalised with water. All samples were adjusted to higher pH with 0.1 M TEAB, supplemented with 0.1% Triton X-100 (10 min, RT), reduced with 10 mM DTT (56°C, 1 h), and alkylated with 25 mM iodoacetamide (30 min, dark). Proteins were TCA-precipitated, acetone-washed, redissolved (∼1 mg/ml in 8 M urea/100 mM TEAB), and digested with Trypsin/Lys-C (1:25, 37°C, overnight). Consecutive dLOP fractions were pooled into ten groups of ∼200 µg protein each prior to digestion. Peptides were desalted on spin columns (Thermo Fisher Scientific), dried by vacuum centrifugation, and submitted for analysis without chemical labelling.

Samples were analysed on a timsTOF HT mass spectrometer (Bruker Daltonics) coupled to a nanoElute 2 UHPLC system. Up to 750 ng of peptides were separated on a PepSep C18 column (150 mm X 150 µm, 1.5 µm) using a 45-min non-linear gradient (5-85% acetonitrile/0.1% formic acid, 800 nL/min, 45°C). Data were acquired in dia-PASEF mode across ten scans covering m/z 100-1700 and ion mobility 0.80-1.35 1/K₀, with dynamic collision energy (20-59 eV). Raw data were searched with DIA-NN 2.0.2 (Demichev et al. 2020) against the *T. foetus* UniProt database (24,634 entries) (The UniProt Consortium, 2025) at 1% global FDR; an additional 5% run-specific protein-level FDR filter was applied to the protein group matrix. Protein quantification used peptidoform scoring, QuantUMS high-precision mode (Grossmann et al. 2026), and the match-between-runs feature within DIA-NN (Demichev et al. 2020) to minimise missing values across runs. Downstream analysis followed the DIA-LOP workflow (McCaskie et al. 2025) with steps adapted from Hutchings et al. (2025). Contaminants and ambiguous protein groups were removed, and missing values were imputed by class: values missing not at random (MNAR; more than two missing values per replicate) were replaced with the minimum observed intensity, while values missing at random (MAR) were imputed by k-nearest neighbours using pRoloc (Gatto et al. 2014). Fraction profiles from dLOP and LOPdc were concatenated and projected by t-SNE (seed 79, perplexity 40, 5000 iterations) and UMAP (30 neighbours, min_dist 0.1) (Breckels et al. 2018).

Subcellular marker proteins were assigned by functional annotation using a combination of sequence homology-, domain- and orthology-based predictors. Protein domains and families were identified with InterProScan 5 (Jones et al. 2014; Blum et al. 2025), using the Pfam (Mistry et al. 2021), PANTHER (Thomas et al. 2021), SUPERFAMILY (Pandurangan et al. 2019) and CATH-Gene3D (Lewis et al. 2018; Sillitoe et al. 2021) member databases. Gene Ontology terms and free-text descriptions were predicted with PANNZER2 (Törönen et al. 2018). Orthology-based functional annotations, including COG categories and KEGG orthology assignments, were obtained with eggNOG-mapper v2 (Cantalapiedra et al. 2021) against the eggNOG 5.0 database (Huerta-Cepas et al. 2019). KEGG orthologues were additionally assigned with KofamKOALA (Aramaki et al. 2020). To bolster marker assignment confidence, N-terminal targeting signals were predicted with TargetP 2.0 (Almagro Armenteros et al. 2019), and subcellular localisation and sorting signals with DeepLoc 2.0 (Thumuluri et al. 2022). Signal peptides and transmembrane domains were predicted using SignalP 6.0 (Teufel et al. 2022). Organelle marker proteins were then manually assigned using a combination of consensus across predictors and orthology to markers from published spatial proteomics datasets, to give a final set of 485 markers across 23 subcellular niches.

### In vitro host cell interaction transcriptomics (*T. foetus* Belfast)

To identify candidate cell surface genes that are upregulated during infection, i.e. upon induction of host-parasite interactions, we measured gene expression using RNA-seq after *T. foetus* (Belfast) cells were applied to a mammalian cell monolayer and calculated the fold change in transcript abundance relative to axenic cell culture. Madine-Darby Canine Kidney (MDCK) epithelial cells were grown in DMEM with 10% foetal bovine serum (FBS) and 1% Penicillin/Streptomycin at 37eC with 5% C0_2_. This cell type has been used previously as an in vitro model of trichomonad-host cell interactions (Silva Filho & De Souza 1988; Pereira-Neves, Nascimento & Benchimol 2012). 200µl of approximately 1×10^5^ parasite cells were added to MDCK monolayers and left for 15 minutes. The media was then aspirated. After co-incubation of trichomonads and MDCK, the monolayer was washed five times with PBS, trypsin-EDTA was added for 30 seconds. This allowed the trichomonads to detach from the monolayer while minimising the number of MDCKs detaching from the flask, as observed by microscopy. As a negative control to provide baseline transcript abundance measurements, parasite cells were grown in a T25 cell culture flask for 24 hours and then all cells were harvested and whole-cell mRNA was extracted as described above. All experiments were done in triplicate.

2 x 151bp Illumina RNA-seq libraries were prepared and sequenced on the Illumina HiSeq 2000 platform. Reads were trimmed to remove low-quality bases and mapped to the *T. foetus* (Belfast) assembly using hisat2 [Kim et al. 2019] with default parameters and max-intronlen 10000. Read counts for each gene was calculated by comparison to the reference sequence annotation using FeatureCounts [Liao et al. 2014]. Individual genes were excluded from analysis if the summed read count across all samples was <100. Read counts were analysed with the R package DESeq2 [Love et al. 2014]. Outlier samples were identified using PCA plots of total expression patterns and removed from downstream analysis. Differential expression values were calculated for each gene when comparing baseline and 15-minute transcriptomes. Significant enrichment in the 15-minute condition was confirmed for trasncripts with log_2_FC > 2 and corrected p-values < 0.05. Log_2_FC in transcript abundance was mapped on to the Cytoscape network, ignoring genes that were not expressed or were not enriched in host cell-attached cultures.

### In vivo transcriptomics (*T. foetus* IA-1)

We recently developed a prepubertal heifer calf model of natural infection using the Iowa-1 strain of *T. foetus* (strain IA-1), which was isolated from a natural infection (Martin et al. 2025). *T. foetus* IA-1 trophozoites were grown in trypticase-yeast extract-maltose (TYM) medium supplemented with adult bovine serum (10%) and 100X penicillin-streptomycin (1%) [Martin et al. 2021]. Cultures were maintained at 35°C and regularly subcultured to maintain cell concentrations of approximately 4×10^5^ trophozoites/mL [Schaut et al. 2017]. Cultures were maintained in sterile 15 mL centrifuge tubes filled completely with media and capped tightly to create an anaerobic environment. All experiments utilized IA-1 strain parasites [Bader et al. 2016]. Studies were conducted under all applicable local laws and approved by the Iowa State University Biosafety and IACUC committees under protocols 18-217 and 21-264.

Cross bred Holstein-Angus heifer calves (70 kg, 6–8 weeks of age) were purchased from commercial dairy operations in Iowa, USA. No twins or twin sibling calves were used in the study. Heifers were infected with 2×10^8^ trophozoites in a total volume of 2 mL TYM delivered directly into the vaginal vault using a 15-gauge feeding needle attached to a syringe [Martin et al. 2025]. Trophozoites were recovered on a weekly basis by swabbing the vaginal vault with a TYM-soaked cotton tip applicator. The cotton tip applicator was placed into a microcentrifuge tube containing 1.5 mL TYM culture medium supplemented with Modified Preston Campylobacter selective supplement (Oxoid LTD, Hampshire, England). Cultures were immediately examined for the presence of trophozoites. Positive cultures were pelleted and resuspended in TRIzol (Invitrogen, Waltham, MA) for RNA extraction.

Total RNA was isolated using TRIzol reagent, according to manufacturer’s instructions. Paired-end RNA sequencing was carried out by the Iowa State University DNA facility using a Illumina NovaSeq 6000 sequencer with 150-Cycle paired-end and an S prime flow cell. rRNA depletion was carried out using a rRNA depletion kit. The experiment was repeated in two consecutive years, using two different groups of heifers.

### In vitro single-cell transcriptomics (*T. foetus* Belfast)

Six samples, three axenic trophozoite cultures and three trophozoite-mammalian epithelia cell (MDCK) cocultures, were prepared for analysis with the Chromium 10x 3’single cell workflow. Samples were prepared for loading onto the 10x chip G as described in the manufacturer’s protocol (user guide Next GEM single cell 3’reagents kits v3.1docCG000204). After the processing time, the chip was removed and the sample GEMS removed and dispensed into a strip tube. The GEM mix was incubated at 53°C for 45 min and 85°C for 5 min. The samples were recovered with Dynabeads MyOne Silane, resuspending the recovered sample in 35µl of modified elution buffer. cDNA primers and amplification mix were added and the samples amplified using the following conditions: 98°C for 3 min, 98°C for 15 sec, 63°C for 20 sec, 72°C for 1 min (12 cycles), 72°C for 1 min, 4°C hold. Products were recovered using 0.6x SPRIselect beads.

cDNA was fragmented at 32°C for 5 minutes and A tailed at 65°C for 30 minutes. This was followed by a double-sided size selection using 0.6x and 0.8x Spriselect beads. The recovered product was adapter ligated followed by a Spriselect purification step. The samples were indexed via PCR for 15 cycles using the following conditions: 98°C for 45 sec 1x, 98°C for 20 sec, 54°C for 30 sec, 72°C 20 sec 15 x, 72°C 1x, 4°C hold. The samples were purified using a double-sided size selection with spriselect beads at 0.6x and 0.8x.

Following the calculation of the molarity using qPCR data, template DNA was diluted to 250pM and denatured for 8 minutes at room temperature using freshly diluted 0.2 N sodium hydroxide (NaOH) and the reaction was subsequently terminated by the addition of 400mM TrisCl pH 8. To improve sequencing quality control 1% PhiX was spiked in. The libraries were sequenced on the Illumina NovaSeq 6000 platform over 2 lanes of an SP flow cell, generating 2 x 150 bp paired end reads.

The raw sequence pairs for each sample, were aligned by the Cell Ranger (v7.2.0) using the *T. foetus* (Belfast) genome sequence and annotation as a reference. The ‘swappedDrops’ (Griffiths et al. 2018) function available within the ‘DropletUtils’ package was used to identify and exclude any sequences which may have originated through these barcode-swapping events. To identify the most informative cells from the remaining droplets, the sequence count associated to these droplets was investigated using different quality metrics: (I) Cell counts; (II) UMI count distribution; (III) Gene count distribution; (IV) UMI counts vs gene counts; (V) Complexity. Considering these metrics, the following criteria were used to filter the dataset for the analysis: (a) number of UMIs equal or above 500; (b) number of genes equal or above 250; (c) Log10GenePerUMI greater than 0.8. As a final step to remove gene counts obtained by spurious alignments, any genes expressed in less than 10 cells were excluded from the analysis.

Raw UMIs counts were normalised to account for the differences in sequencing depth per cell using ‘sctransform’ (Hafemeister and Satija, 2019) within the Seurat package, which applies a regularised negative binomial model to rescale the UMI counts. To compare the axenic and cocultured samples, the samples from each dataset were integrated using the Harmony package [Korsunsky et al. 2019]. Common sets of expressed genes are sorted regardless of sample origin, such that the presence of the same cell populations among the conditions can be identified, as well as possible batch effects as possible confounders of the biological variation between conditions.

After normalisation, the data were partitioned into clusters including cells with highly similar gene expression, the ‘FindCluster’ function available within the Seurat package was used. This function was run setting the resolution to 0.8. To compare gene expression among clusters and to identify highly expressed genes in each, the ‘FindAllMarkers’ function within the Seurat package was used. The function applies the Wilcoxon Rank Sum test for the comparison, a minimum 0.25 log2 fold-change of 0.25 filter was applied to select significantly differentially expressed genes between clusters.

### Strain resequencing and population genetics

DNA sequence data was obtained for four additional *T. foetus* strains to estimate the population variation of each cell-surface gene. These were strain BP4 (ATCC30003, bovine preputial washings from Beltsville, Maryland (1956)), strain DK2 (ATCC30231, bovine preputial washings from Davis, California (1967)), strain KV1 (ATCC30924, naturally infected bovine from Czechoslovakia (1962)) and strain UT (ATCC30232, bovine preputial washings from Beltsville, Maryland (1967)). DNA was sequenced on the Illumina HiSeq 2000 platform. To identify single nucleotide polymorphisms (SNP), the 2 x 151bp reads were trimmed to remove low-quality bases and mapped to the *T. foetus* (Belfast) assembly using BWA [Li & Durbin 2010] run with the default parameters. Following mapping putative genomic variation was identified using the GATK4 pipeline [Van der Auwera & O’Connor 2020]. Indels and variant positions with QD < 2.0, FS > 60.0, MQ < 40.0, MQRankSum < - 12.5 or ReadPosRankSum < −8.0 were excluded from the variant list to produce a filtered SNP list. For each SNP position, individuals were classified as missing if the base was supported by fewer than 3 reads in that individual. Population genetic analysis of intra-species *T. foetus* variation was calculated for each of the 106,585 SNPs. SNPs within coding sequences were identified using biopython and the reference assembly annotation. Allele frequencies and coding SNPs resulting in non-synonymous changes were identified on a per-position basis through comparison of the altered codon with that of the reference annotation. π values were calculated for each SNP using vcftools [Danecek et al. 2011]. As a measure of antigen-relevant population diversity, the number of non-synonymous amino acid replacements predicted for each cell-surface gene was mapped on to the Cytoscape network.

### Peptide microarray and epitope discovery

51 *T. foetus* predicted cell-surface proteins were selected based on their upregulation during infection and low sequence polymorphism. To measure the immunogenicity of these 51 proteins, a peptide microarray was created and assayed this with serum from experimentally infected bovines. To create the array, the 51 predicted protein sequences were elongated with neutral GSGSGSG linkers at the C- and N-terminus to avoid truncated peptides. The elongated antigen sequences were then converted into 15 amino acid peptides with a peptide-peptide overlap of 12 amino acids. The resulting linear peptide microarrays contained 11,274 different peptides printed in duplicate (22,548 peptide spots) and were framed by additional HA (YPYDVPDYAG, 316 spots) control peptides.

Serum samples were obtained from four bovines before and after experimental infection with *T. foetus* (strain IA-1). For each assay, blocking buffer (Rockland buffer MB-070) was applied to the microarray for 30 minutes, before the serum (diluted 1:1000 in washing buffer (PBS, pH 7.4 with 0.05% Tween 20) with 10% blocking buffer) was applied for 16 h at 4°C and shaking at 140 rpm. Washing buffer was then applied three times for 10 sec to remove unbound serum. Secondary antibodies were rabbit anti-bovine IgG (Fc) DyLight800 (0.5 µg/ml) and applied for 45 min staining in incubation buffer at RT. The control antibody was mouse monoclonal anti-HA (12CA5) DyLight680 (0.5 µg/ml) and was applied for 45 min staining in incubation buffer at RT. Antibody binding to the microarray was measured using a LI-COR Odyssey Imaging System, scanning offset 0.65 mm, resolution 21 µm, scanning intensities of 8/8 (red = 700 nm/green = 800 nm). The additional HA control peptides framing the peptide microarrays were simultaneously stained with the control antibody as internal quality control to confirm the assay performance and the peptide microarray integrity.

The custom isCSP peptide microarray was pre-stained with the secondary and control antibodies to investigate background interactions with the 11,274 different peptides that could interfere with the main assays. Microarray image analysis was done with PepSlide® Analyzer (Pepperprint Gmbh, Heidelberg, Germany), which breaks down fluorescence intensities of each spot into raw, foreground and background signal, and calculates averaged median foreground intensities (a.u.) and spot-to-spot deviations of spot duplicates. We tolerated a maximum spot-to-spot deviation of 40%, otherwise the corresponding intensity value was zeroed. We interpreted the difference in spot fluorescence intensity between pre- to post-exposure serum assays to be an indication of the immunogenicity of the peptide following infection. To ensure consistency, spots that did not respond to post-exposure serum in at least three of four replicates were ignored.

Following this initial microarray, a second microarray containing 53 cysteine peptidase C1 (Fam109) sequences annotated in the *T. foetus* (Belfast) genome was created likewise and assayed in the same manner.

### Confocal immunofluorescent microscopy

*T. foetus* culture at high density (4×10^6^ cells/ml) was harvested by centrifugation at 1.4kxg for 5 minutes at RT and washed once with 300 µl of PBS. Cells were fixed by suspending in 300 µl of 4% PFA and incubating at RT for 30 min. The fixed cell solution was added to a 24-well plate well containing a poly-L-lysine-coated cover slip and incubated for 20 min at RT. Cells were pelleted onto the coverslip by centrifugation at 1000xg for 5 min. After centrifugation, the liquid was removed. Non-specific binding sites were blocked by the addition of 300 µl of 3%BSA in 1xPBS for 1 hr. After blocking, the liquid was removed.

The first 229 amino acids representing the CBM32-like, galactose-binding domain of KHU34_023058 was expressed in *E. coli* and used to raise polyclonal antibodies in rabbits (Genscript, U.K.). To introduce the primary antibody, 50 µl of primary antibody solution (5 µg/ml) was applied to the middle of the cover slip and incubated at 4°c overnight. After overnight incubation, the slips were washed three times with 1xPBS. To introduce the secondary antibody (Goat anti-Rabbit IgG (H+L) Cross-Adsorbed Secondary Antibody, Alexa Fluor™ 594 (Thermo Fisher, A-11012)), 50 µl of secondary antibody solution (5 µg/ml) was applied to the middle of the cover slip and incubated at RT for 1 hour. After incubation, the slips were washed three times with 1xPBS. To stain the nucleus Hoechst dye stock solution was first prepared by dissolving 100 mg of Hoechst 33342 (Fisher Scientific, 11544876) into 10ml of DI. The stock solution was diluted 1:2000 into a working solution. 50 µl of the working Hoechst solution was added to the cover slips and incubated at RT for 5 minutes whilst shielded from light. After incubation, the slips were washed three times with 1xPBS. Cover slips were then left to dry for 10 minutes at RT. After drying, coverslips were mounted onto clean glass microscopy slides with ProLong™ Gold Antifade Mountant (Invitrogen, P36930). Coverslips on slides were left to ‘set’ at RT whilst shielded from light for 5-10 minutes then kept at 4°c within a slide box until used in imaging.

Widefield fluorescent images were collected using a Nikon Ti-E microscope, equipped with a Nikon Plan Fluor Ph3 100X 1.3 NA lens. A Sola SE Light Engine (Lumencor) was used for fluorescence illumination. Hoechst 33342 was imaged using 360/20 (excitation) and 460/50 (emission) filters, and Alexa Fluor 594 was imaged using 535/50 (excitation) and 590LP (emission) filters. Images were captured using a Zyla sCMOS camera (Andor). NIS-Elements AR 5.02.01 software was used for acquisition.

## Acknowledgements

We acknowledge the use of the Newcastle University Bioimaging Facility in this work. Thanks to Yong-In and Thomas Krueger for help in spatial proteome data processing.

## Author Contributions

A.P.J., R.P.H., R.W. and M.T.B. wrote and edited the manuscript. A.P.J., K.A.M., S.B., E.S., A.H., M.B., N.B., S.C., C.W.D., L.L., and C.H. were responsible for methodology, investigation and analysis. A.P.J., R.P.H. and M.T.B. supervised and conceptualized the project and secured funding.

## Funding

This work was supported by the United States Department of Agriculture (USDA-NIFA 2022-67015-37124) and the Frank K. Ramsey Endowed Chair at Iowa State University College of Veterinary Medicine. E.S. and A.H. were supported with studentships from the UK Biotechnology and Biological Sciences Research Council Doctoral Training Partnership program for Newcastle, Liverpool, and Durham. S.B. is supported by the Indian Department of Health Research (Grant No. SUG-2026-1713).

## Data Availability

The final genome assembly is deposited in Genbank with accession GCA_905133005.1 (Bioproject PRJEB41567). All raw sequence data relating to genome and transcriptome sequencing is deposited in the European Nucleotide Archive under Bioproject PRJEB128169; accession numbers are provided in Table S4. The mass spectrometry proteomics data have been deposited to the ProteomeXchange Consortium via the PRIDE partner repository with the dataset identifier PXD075690 and 10.6019/PXD075690.

## Notes

### Competing Interest Statement

The authors have declared no competing interest.

