## Supplementary Material for "Multi-omic characterisation of *Tritrichomonas foetus* cell surface antigens"

**A list of gene families in Figure 1 with structural annotation:**

**1-2**. sialidase-like

**3**. phospholipase B

**4-5**. phospholipase C

**6**. nucleoside triphosphatase

**10**. growth factor receptor-like

**18**. rhamnogalacturonan lyase family 1

**19-24**. pectin lyase-like

**29**. legume-like lectin

**31-34**. pectin lyase-like

**36-38**. galactose-binding protein

**39**. serine carboxy-peptidase, S28

**40**. DUF4838

**42**. pectin lyase-like

**44**. transmembrane protein 131-like

**46**. pmp-like surface protein

**52**. prenyltransferase

**54**. metalloprotease, M8

**55**. cation channel protein

**58**. glycosyl hydrolase, fam31 (alpha-glucosidase)

**59**. glycosyl hydrolase, fam29 (alpha-fucosidase)

**60**. glycosyl hydrolase, fam43 (arabinanase)

**62**. phosphoglycerate mutase
**65**. serine peptidase, S8 (subtilisin-like)
**69**. Metallopeptidase, M28
**71**. NOMO-like domain protein
**72**. glycosyl hydrolase, fam95 (alpha-fucosidase)
**73**. lecithin:cholesterol acyltransferase
**75**. alpha/beta hydrolase
**78**. growth factor receptor-like
**79**. Metallopeptidase, M60 (enhancin-like)
**80**. EGF-like domain protein
**81**. PSI domain protein
**82**. histidine kinase
**86**. bspA surface protein
**89-90**. transmembrane protein, GPR107/GPR108-like
**92**. meckelin domain
**93-94**. TM2 domain protein
**95**. palmitoyltransferase
**97**. sulfite exporter
**98**. phospholipid methyltransferase
**100-102**. tweety domain protein
**103**. tectonic domain protein
**104**. glucosidase II beta subunit
**105**. His-Me finger endonuclease
**107**. Mir domain receptor
**108**. glycosyl hydrolase, fam16 (beta-glucanase)
**109**. cysteine peptidase, C1
**110**. cysteine peptidase, C13
**111**. glycosyl hydrolase, fam13 (alpha-amylase)
**112**. glycosyl hydrolase, fam3 (beta-hexosaminidase)
**113**. glycosyl hydrolase, fam35 (beta-galactosidase)
**115**. legume-like lectin
**116**. glycosyl hydrolase, fam27 (alpha-galactosidase)
**117**. chaperone protein
**118**. histidine phosphatase
**119**. glycosyl hydrolase, fam38 (alpha-mannosidase)
**120**. glycosyl hydrolase, fam20 (beta-hexosaminidase)
**121**. deoxyribonuclease II
**123**. growth factor receptor-like
**126**. glycosyl hydrolase, fam36 (aldolase)
**127**. glycosyl hydrolase, fam2 (beta-galactosidase)
**129**. haloacid dehalogenase
**134**. pmp-like pectin lyase
**136**. pectin lyase-like
**139**. glycosidase
**140-141**. saposin
**142-143**. phospholipase C
**145**. tectonic domain protein
**146**. phospholipase B, SGNH hydrolase-type
**149**. HSP90
**150**. glutaredoxin
**151**. phospholipase C
**152**. HSP40
**153**. HSP70

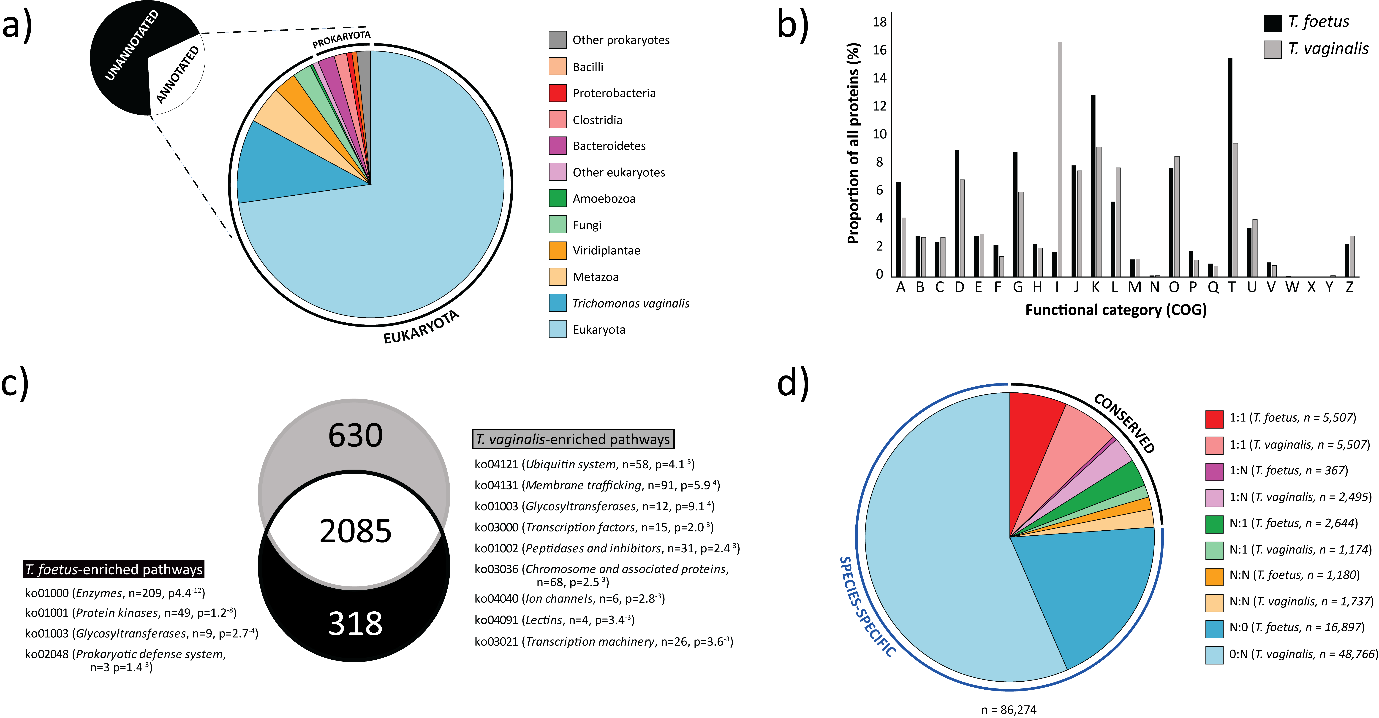

**Supplementary Figure 1. Genome properties of *T. foetus* in comparison with *Trichomonas* *vaginalis*. a)** A majority of *T. foetus* genes (68.9%) are unannotated because they lack any homology to known proteins, as determined by EGGNOG-mapper. The taxonomic affinities of annotated genes is presented; 533 *T. foetus* genes (6.4% of all annotations). **b)** Allocation of annotated genes to COG functional categories; the proportion of each category is compared between species. The proportions of conserved genes in functional categories is generally similar in *T. foetus* and *T. vaginalis* except for categories I (‘Lipid metabolism’), which is more abundant in *T. vaginalis*, as well as D (‘cell cycle/mitosis’), G (‘carbohydrate metabolism’), K (‘transcription’), and T (‘signal transduction’), all of which are more abundant in *T. foetus*. In fact, the two species have roughly equal numbers of genes in these categories, but the large disparity affecting ‘I’ depresses the proportions of other *T. vaginalis* categories. **c)** A Venn diagram showing the number of KEGG orthology (KO) terms mapped to genes in both species, and those terms found in one species only. To examine the possible roles of species-specific KO terms, these were allocated to BRITE functional categories; the frequencies of each category among species-specific KO terms relative to all KO terms were compared with a hypergeometric test to identify BRITE categories that were enriched (overrepresented) among species-specific KO terms. Of 1979 proteins annotated with category ‘I’ in T. vaginalis, 1869 are paralogs of a bacterial-type ankyrin protein. *T. foetus* lacks this gene family. This expansion probably also accounts for two *T. vaginalis*-specific KEGG terms, i.e. ‘Prokaryotic defense system’ and ‘Ubiquitin system and membrane trafficking’ (Figure S1C). These data are recorded in Data File 1. **d)** Classification of gene clusters derived from Orthofinder sequence clustering. Conserved gene clusters (23.9%) contain sequences from both species, and include 1 single-copy orthologs (1:1), or orthologs with some paralogy in one species (1:N, N:1), or paralogy in both species (N:N). Species-specific clusters (76.1%) have multiple sequences from one species (N:0, 0:N). These data are recorded in Data File 2.

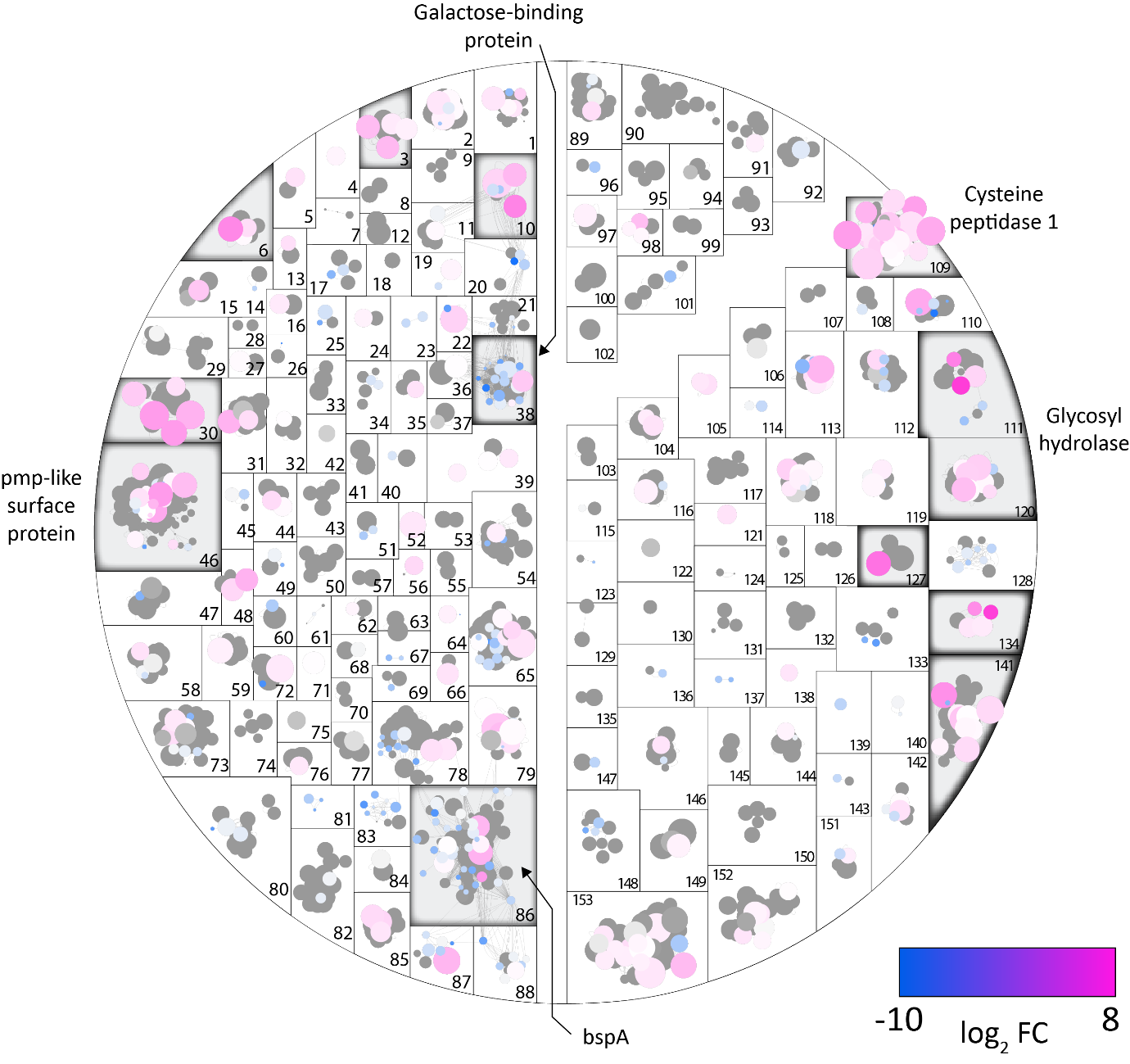

**Supplementary Figure 2. Differential expression of putative *T. foetus* cell surface genes.** Fold change in gene expression is overlaid on the cell surface gene family network. Gene expression of axenic trophozoites is those exposed to host cell co-culture for 15 minutes. Node size denotes in vitro transcript abundance (log TPM) and node shade denotes the magnitude of positive (pink, increased in co-culture) and negative (blue, decreased in co-culture) fold change. Genes showing no significant change in expression between the two conditions are shaded grey. Gene families with notable differential expression values are highlighted. Gene ontology enrichment analysis identified a few functional terms among the that were downregulated in host cell coculture. Significant enrichment of *kinase activity* (272 genes, p_adj_ = 3.38^-8^) and *ion binding* (448 genes, p_adj_ = 4.98^-4^) reflects diverse protein kinases that become less abundant in the presence of host cells, while *DNA binding* (124 genes, p_adj_ = 2.67^-19^) was significant due to downregulation of numerous *myb*-like transcription factors, which was seen previously in cats infected with *T. foetus* (Alonso et al. 2022). The two observations may be linked, with the downregulation of cellular signalling cascades being a response to host contact resulting in widespread changes to regulation of gene expression (although the transcription factors might equally be responsible for downregulation of kinase genes). 295 downregulated transcripts (7.7%) belonged to isCSP families (significantly more than expected, z=5.02, p<0.0001). Most prominent among these transcripts were a Fam30 member (KHU34_001129, log_2_FC = -9.8), Fam80 trichomonad-specific growth factor-like proteins (KHU34_005450, log_2_FC = -9.7; KHU34_002639, log_2_FC = -6.6; KHU34_001852, log_2_FC = -6.5), and two families of *T. foetus*-specific transmembrane protein, Fam38 (KHU34_023051, log_2_FC = -8.0; KHU34_023058, log_2_FC = -6.9) and Fam83 (KHU34_011502, log2FC = -9.5; KHU34_017946, log2FC = -6.7).

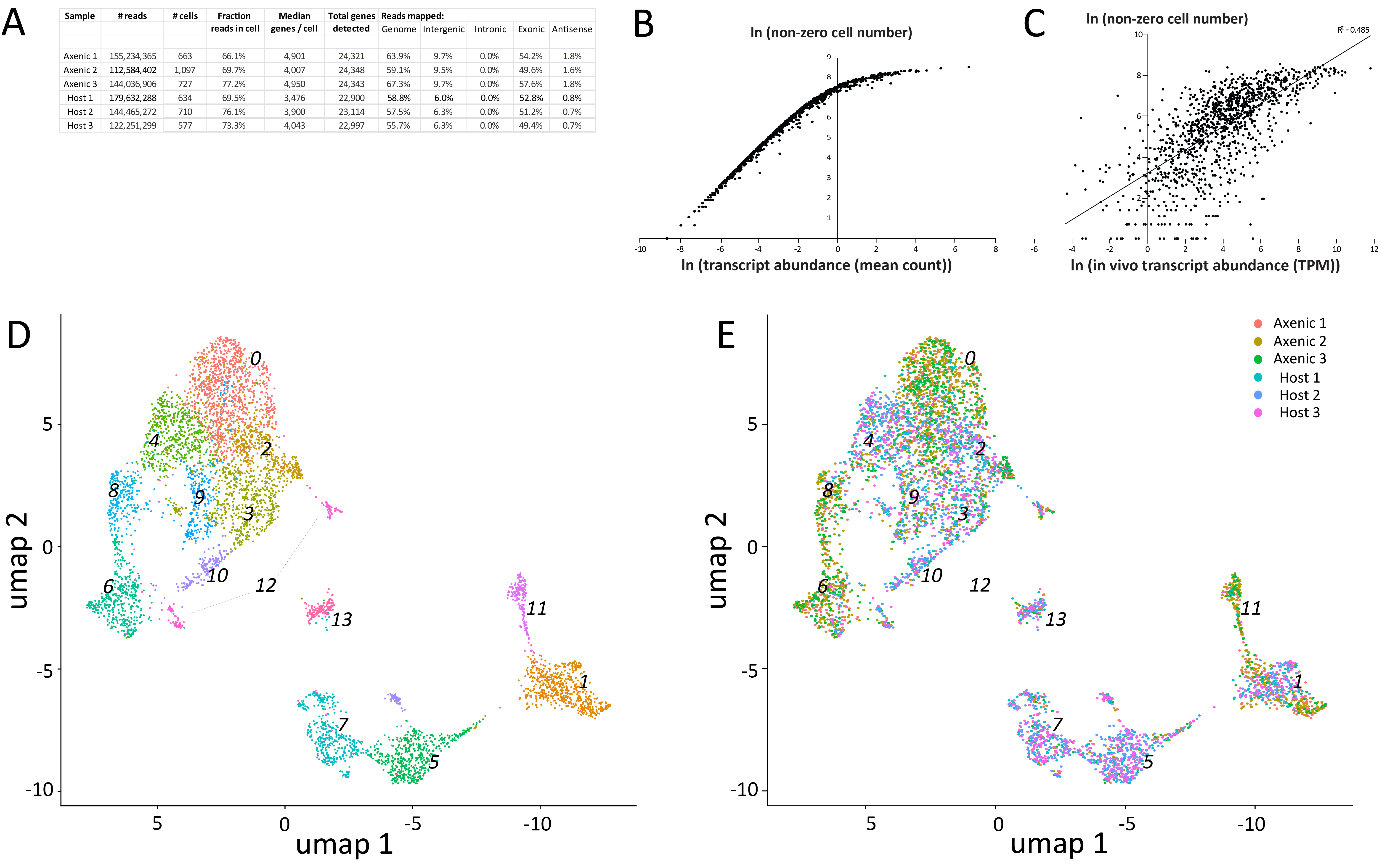

**Supplementary Figure 3. Summary statistics for scRNA-seq. A.** Summary table of single-cell RNA-sequencing. **B.** Natural log-plot of transcript abundance (mean read count over all non-zero cells) vs. number of non-zero cells. **C.** Natural log-plot of in vivo abundance of 1,143 isCSP transcripts (see Data File 4) vs. number of non-zero cells. **D.** Cell clusters identified by the Seurat package. The data were plotted using Uniform Manifold Approximation and Projection (UMAP), a visualising technique able to represent multidimensional data within a two-dimension plot. **E.** Sample information mapped on to cell clusters, showing that clusters 0, 6, 8 and 11 consist predominantly of axenic trophozoites, while clusters 2, 4, 5, 7, 10 and 13 consist predominantly of host co-cultured trophozoites.

Gene ontology enrichment analysis failed to provide strong explanations for the cluster structure. Transcripts differentially expressed by cluster 5 are enriched for oxidoreductase activity (GO:0016491 *oxidoreductase activity* p_adj_=4.50^-6^) and carboxylic acid metabolism (GO:0019752 *carboxylic acid metabolic process* p_adj_=1.10^-2^), while those in cluster 13 are enriched for protein transport and modification in the ER (GO:0005783 *endoplasmic reticulum* p_adj_=1.47^-14^, GO:0015833 *peptide transport* p_adj_=2.92^-3^, GO:0006487 *protein N-linked glycosylation* p_adj_=3.85^-3^), for example of sec protein subunits (TRFO_09681 preprotein translocase, SecY subunit, TRFO_26118 Protein transport protein Sec61 subunit gamma, TRFO_36605 preprotein translocase, SecY subunit). Taken together, transcripts that are differentially expressed in co-cultured cells are enriched for stabilisation of protein structure (GO:0006457 *protein folding* p_adj_=3.42^-4^, GO:0051082 *unfolded protein binding* p_adj_=4.03^-5^) due to the abundance of transcripts encoding heat shock proteins, calnexin and calreticulin. But these effects are weak and probably indicate intracellular processes, rather than secretion.

Transcripts preferentially expressed in other cell clusters are enriched for various functions, consistent with cells in various conditions. Cluster 6 enriched for nucleosome structure, transcription and flagellum assembly (GO:0000786 *nucleosome* p_adj_=1.00^-38^, GO:0006352 *DNA-templated transcription*, *initiation* p_adj_=8.76^-7^, GO:0060271 *cilium assembly* p_adj_=5.63^-6^), due to abundant histones and transcription factors that perhaps indicates actively dividing cells. In contrast, Cluster 9 transcripts are enriched for stress response (GO:0033554 *cellular response to stress* p_adj_=7.70^-15^) including genes such as DNA misrepair domain-containing protein, DNA repair protein RAD51 1 and BRCA2 repeat family protein. Although these effects are too weak to fully account for the cell clusters, they are consistent with populations of cells at different cell cycle stages, engaged with host cells or not.

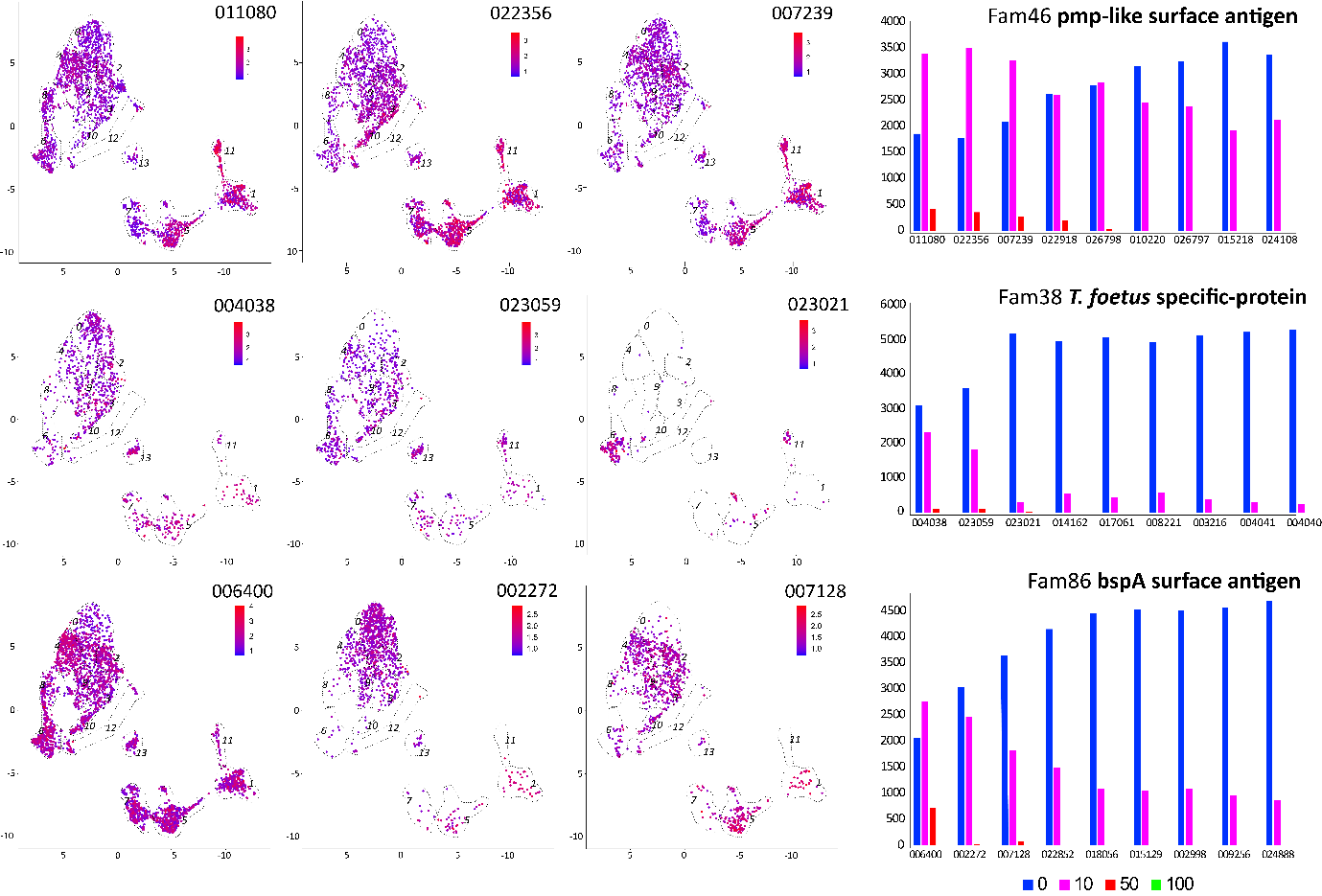

**Supplementary Figure 4. Expression of three *T. foetus* cell surface gene families in single cells.** Expression of Fam46 (pmp-like surface antigen, top row), Fam38 (species-specific type-1 transmembrane protein, middle row) and Fam86 (bspA, bottom row)are represented by cluster plots (left, showing three most abundant transcripts) and frequency distributions (right, showing nine most abundant transcripts). Each cluster plot shows the abundance of the named transcript, (“KHU34_” prefix has been removed for clarity), in each non-zero abundance cell. The boundaries of cell clusters are noted by dashed lines. After allocating all cells to four abundance bins, the frequency distributions of these categories is shown for the nine most abundant transcripts.

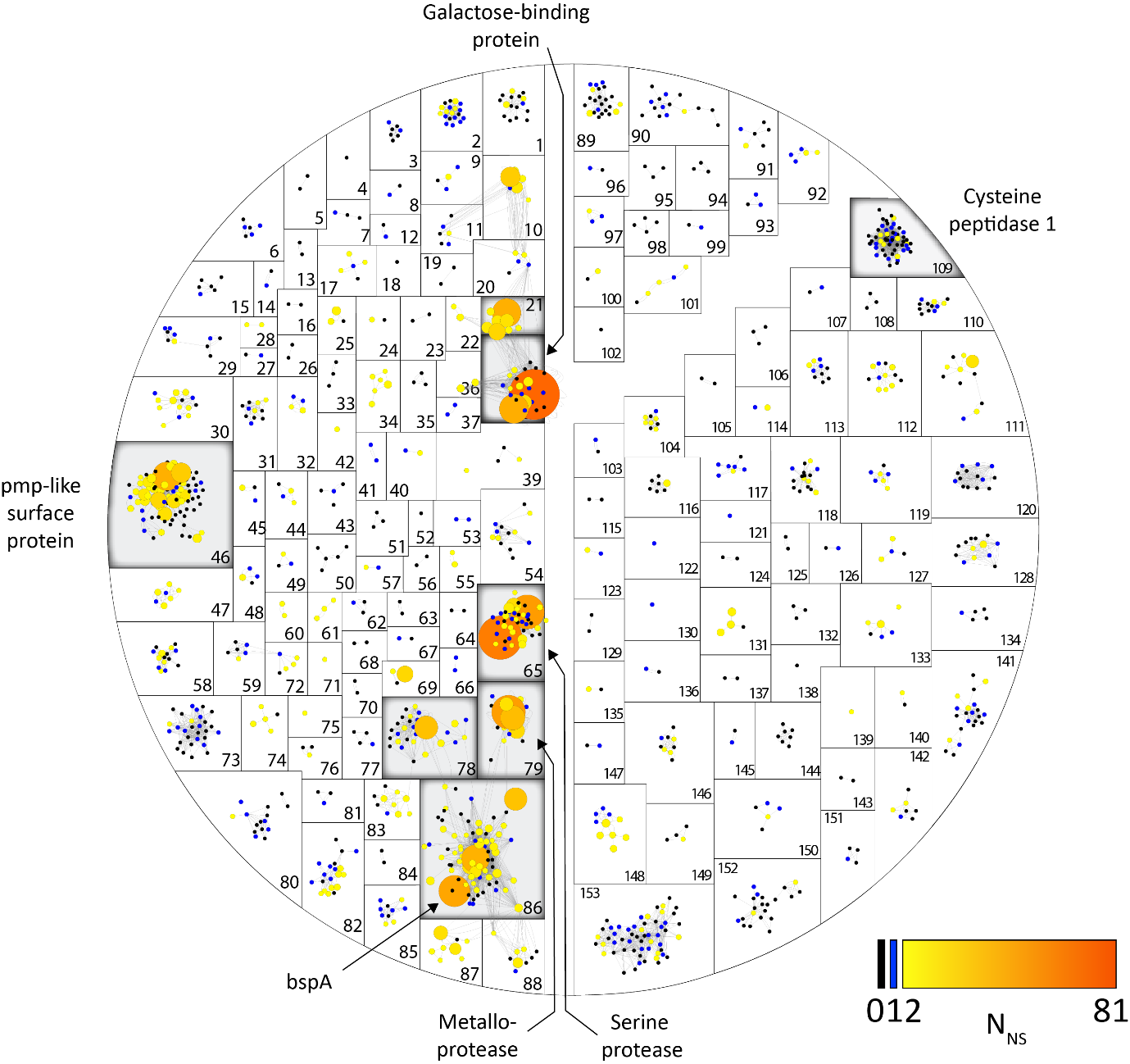

**Supplementary Figure 5. Polymorphism of putative *T. foetus* cell surface proteins.** Single-nucleotide polymorphisms were identified by mapping four cosmopolitan *T. foetus* strain genomes to the *T. foetus* Belfast sequence. The number of non-synonymous amino acid substitutions (N_NS_) was inferred for all nodes the cell surface gene family network. Genes without non-synonymous substitutions are shaded black. Genes with a single non-synonymous substitution are shaded blue. Genes with notably high numbers of non-synonymous substitutions are highlighted.

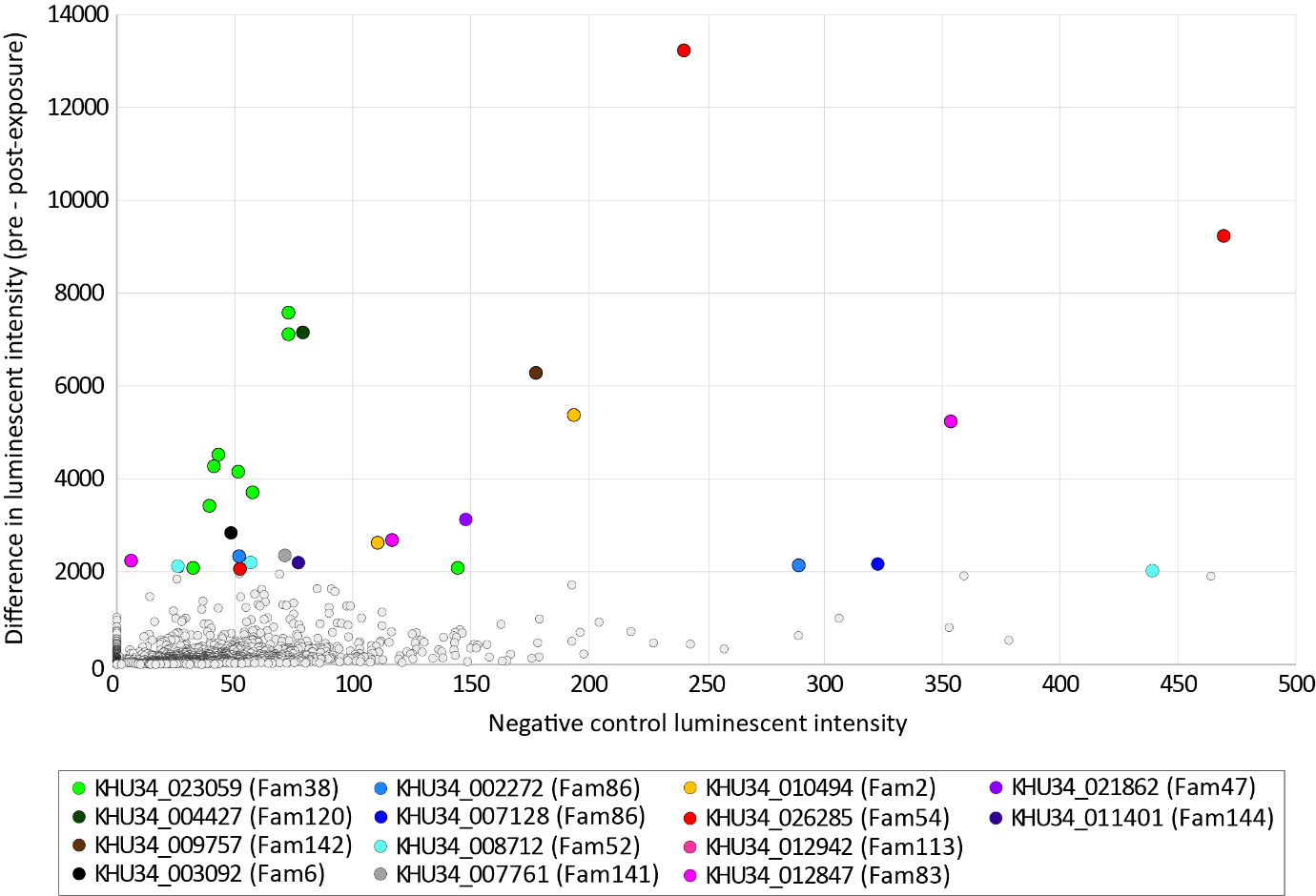

**Supplementary Figure 6. Peptide array responses to *T. foetus*-exposed bovine serum.** A peptide array representing 53 predicted cell-surface antigens was assayed with bovine serum from animals before and after infection with *T. foetus*. Antibody binding of array peptides was measured by luminescence intensity. The immunogenicity of each peptide is measured as the difference in luminescence to pre- and post-exposure serum. This is plotted against the background response level (serum from naïve negative controls) to identify peptides with strong antigenicity only after infection. Notable peptides (i.e. y-axis >2000) are labelled with family and gene name. These data are presented in Data File 7.
